# Widespread Inputs to the Nucleus of the Brachium of the Inferior Colliculus Connect Auditory Processing with Circuits Involved in Stress and Defensive Behavior

**DOI:** 10.64898/2026.12.14.773838

**Authors:** Dayanara B. Lohr, Thomas Hogan, Marina A. Silveira, William A. Noftz, Molly Enrick, Michael T. Roberts, Jeffrey G. Mellott, Brett R. Schofield

## Abstract

The nucleus of the brachium of the inferior colliculus (NBIC) is a large midbrain nucleus associated with spatial hearing, orienting, and auditory modulation of attention. Understanding the functional contributions of the NBIC has been limited by a lack of information on its inputs. Anterograde tracing studies identified projections to the NBIC from the inferior colliculus, auditory cortex and a few non-auditory regions, but there has not been a general survey of inputs to the NBIC. We used retrograde tracers to identify inputs to the NBIC in adult mice. We confirmed inputs from the auditory cortex and inferior colliculus and discovered substantial inputs from the auditory thalamus, superior olivary complex, cochlear nucleus and nuclei in and around the lateral lemniscus. These results suggest that the NBIC may respond very soon after an acoustic stimulus while integrating information from higher auditory centers.

Additionally, we found inputs to the NBIC from more than two dozen non-auditory regions, including visual and somatosensory systems (e.g., visual cortex, cuneate nucleus), classic modulatory nuclei (e.g., raphe nuclei, locus coeruleus, pontomesencephalic tegmentum) and locomotion centers (e.g., cuneiform nucleus, globus pallidus) as well as circuits involved in stress (e.g., ventromedial hypothalamus) and defensive behavior (e.g., periaqueductal gray, zona incerta). Inputs from the visual and somatosensory systems could support multisensory integration by the NBIC. Inputs from nuclei involved in stress and defensive behaviors suggest that the responses of NBIC neurons to external stimuli could be modulated by stress and that the output from the NBIC could contribute substantially to defensive behaviors, a role consistent with NBIC projections to the superior colliculus and extra-lemniscal nuclei of the auditory thalamus.

## 1 INTRODUCTION

The nucleus of the brachium of the inferior colliculus (NBIC)^1^ is a large nucleus nestled among the axons traveling between the inferior colliculus (IC) and the auditory thalamus (Morest and Oliver, 1984). The main outputs from the NBIC are to the auditory thalamus and the superior colliculus (Kudo et al., 1984; King et al., 1998). These projections have been associated with a wide range of functions. NBIC projections to the thalamus terminate in the extra-lemniscal auditory nuclei, which are associated with multisensory responses and projections to multiple cortical areas as well as to the basal ganglia and amygdala (Calford and Aitkin,1983; Kudo et al.,1984; Le Doux et al., 1985). Anderson and Linden (2011) suggested that these thalamic areas may be important for detecting changes in acoustic stimuli and for analyzing stimulus context. NBIC projections to the superior colliculus (SC) provide information about the spatial location of an auditory stimulus (Thiele et al.,1996; Schnupp and King, 1997; Jiang et al., 1997; King et al.,1998; Nodal et al., 2005; Slee and Young, 2013, 2014; Bednárová et al., 2018). The projections to the SC are topographic, supporting the alignment of spatial maps associated with different sensory systems and contributing to a variety of behaviors, including orientation toward objects of interest and defensive behaviors. Of particular interest is a recent demonstration in mice that NBIC projections to the SC are critical for directing attention to a specific visual stimulus based on auditory cues (Hu and Dan, 2022).

Understanding how the NBIC supports multiple functional roles has been hindered by a lack of information on its inputs. The use of retrograde tracers to identify NBIC inputs has been limited to analysis of its connections with the superior colliculus (Doubell et al., 2000; Nodal et al., 2005; Bednárová et al.,2018). Results from studies placing anterograde tracers in other brain areas have demonstrated projections to the NBIC from the inferior colliculus (Moore and Goldberg, 1963, 1966; Kudo and Niimi, 1980; Beebe, Silveira et al., 2022) and from the auditory cortex (Diamond et al., 1969; Andersen et al., 1980; Saldaña et al., 1996; Winer et al., 1998; Kimura et al., 2004; Budinger et al., 2006; Mellott et al., 2014a). Whether the NBIC receives input from other auditory nuclei is unknown. Separate anterograde studies identified somatosensory inputs from the dorsal column nuclei (Wiberg and Blomqvist, 1984; Wiberg et al., 1987) and basal ganglia inputs from the globus pallidus (Shinonaga et al., 1992). Here, we use anatomical tracing methods to provide the first broad analysis of auditory and non-auditory inputs to the NBIC.

We deposited retrograde tracers into the NBIC. We found labeled neurons in expected auditory regions, i.e., the IC and the auditory cortex (AC), and a surprising number of additional auditory regions, including the cochlear nucleus, several nuclei in the superior olivary complex (SOC), nuclei in and around the lateral lemniscus, the semilunar nucleus, the ventral tectal longitudinal column and several extra-lemniscal nuclei of the auditory thalamus. In addition, we found inputs to the NBIC from more than two dozen non-auditory regions, including regions associated with visual and somatosensory systems (e.g., lateral posterior thalamus, dorsal column nuclei), classic modulatory systems (e.g., raphe nuclei, locus coeruleus, pontomesencephalic tegmentum), locomotion (e.g., cuneiform nucleus, globus pallidus), stress (e.g., ventromedial hypothalamus) and defensive behavior (e.g., periaqueductal gray, zona incerta). These results suggest that the NBIC could integrate multisensory inputs with modulation by arousal, attention and the level of threat posed by a stimulus. The projections from the NBIC to the superior colliculus and to the thalamus could play an important role in coordinating defensive behavior.

## 2 METHODS

All procedures are consistent with NIH guidelines and were approved by the Institutional Animal Care and Use Committees of the Northeast Ohio Medical University (NEOMED) or the University of Michigan. Efforts were made to minimize pain and the number of animals needed for the study.

### 2.1. Animals and tracer deposits

Methods used here were similar to those described previously (e.g., Schofield et al., 2025).

#### 2.1.1. Mouse strains

Seventeen mice were used (6 females, 11 males). None of the experiments reported here required the use of transgenic mice, but we were able to minimize the number of mice required for research by using mice from breeding colonies established for other projects. Two strains of mice were used at the University of Michigan: NPY-hrGFP, JAX #006417 (2 males, 2 females); and NPY-FlpO x Ai65F (JAX # 030211 bred with JAX # 032864; 1female, 1 male). These lines are congenic with a C57BL/6J background or on a mixed genetic background. C57BL6J mice undergo age-related hearing loss due to the *Cdh23^ahl^* mutation (Noben-Trauth et al., 2003). The onset of hearing loss occurs around P90. Experiments reported here were conducted on mice aged P21 – P65 to minimize potential effects of age-related hearing loss.

Three strains of mice were bred and used at NEOMED. One male was *ChATCre^,Cdh23WT^*(ChAT-Cre) which expresses Cre-recombinase under the choline acetyltransferase promoter (i.e., in cholinergic cells). Mice of this strain are homozygous for the wild-type *Cdh23* allele (and therefore do not suffer the early-onset high-frequency hearing loss typical of the C57BL/6J background; Beebe et al., 2020). Three additional male mice were ChAT-Cre mice bred with Ai14 reporter mice (JAX # 007914), in which cholinergic neurons are labeled with tdTomato. Seven mice (4 male, 3 female) were the offspring of VGAT-Cre (JAX #028862) bred with normal hearing mice (CBA/CaJ, JAX Strain #000654). Thus, none of the NEOMED-bred mice carried the mutant *ahl* allele which leads to age-related hearing loss associated with the C57BL/6J mouse line. We did not find any differences in the results across mouse lines that could be attributed to the strain, sex or age of the animals.

#### 2.1.2. General surgical procedure

Surgery was conducted with sterile instruments and aseptic technique. Animals were anesthetized with isoflurane (2–4% for induction, 1–2% for maintenance) in oxygen. Atropine sulfate (0.04 mg/kg, i.p.) was given to some mice to minimize respiratory secretions. Ophthalmic ointment (Moisture Eyes PM, Bausch and Lomb) was placed in each eye to prevent corneal drying. The head was shaved and disinfected. The animal was placed in a stereotaxic frame (Leica AngleTwo [RRID: SCR_024708] or Kopf Instruments Model 930-B). A feedback-controlled heating pad was used to maintain body temperature. The scalp was incised and a craniotomy was made with a high-speed drill (Foredom Electric, High Speed Rotary drill). Either a retrograde tracer or a viral vector was deposited through a glass micropipette mounted on an injector that was oriented vertically or rotated caudally 25 degrees in the parasagittal plane. Vetbond adhesive (3M) was used to close the incision. All mice received injections for extended postoperative pain relief (Meloxicam ER, 4 mg/kg, s.c., Zoopharm; or buprenorphine ER, 1 mg/kg, s.c., or carprofen, 5 mg/kg, s.c.). Lidocaine jelly (2%, Akorn Inc.) was applied to the incision for some mice. The animal was placed in a clean cage for postoperative monitoring until it could walk without difficulty, then returned to the animal care facility.

#### 2.1.3. Retrograde tracer injections

Tracer deposits were aimed at the central part of the rostro-caudal extent of the NBIC, corresponding to the midbrain-like region of the NBIC (cf., Ito et al., 2026). Retrograde tracer was deposited in the NBIC in 8 mice. Two retrograde tracers were used: red RetroBeads (RB)(Lumafluor; undiluted or diluted to 50% or 25% in deionized water) and green RetroBeads (GB)(Lumafluor, Type IX; undiluted). GB (100-200 ul) were injected in 2 NPY-Ai65F mice (1 female, 1 male; P56). RB (20-200 nL) were injected in 4 NPY-hrGFP mice (2 females, 2 males; age P38-P65) and 2 VGAT-Cre mice (male, age 8 months). Tracer deposits were made through a glass micropipette (tip inside diameter 30-60 μm) attached to a Nanoject III injector (Drummond Scientific Co.).

#### 2.1.4. Injection of viral vectors

We used virally-driven expression of fluorescent proteins to provide anterograde labeling of inputs to the NBIC from several brain areas. First, we took advantage of unpublished data from a previous series of experiments in which neurons in the SOC or IC were labeled (Schofield et al., 2025). The previous study described projections to the ventral tectal longitudinal column (TLCv); here, we analyzed the projections to the NBIC. Briefly, adeno-associated viral (AAV) vectors leading to the expression of EYFP or mCherry driven by the hSyn promoter were injected into the SOC or IC. Viral vectors were injected through a glass micropipette into the SOC (in 2 VGAT-Cre female mice, 7-10 months old) or into the IC (four male mice; age 5-8 months, 2 VGAT-Cre, 2 ChAT-Ai14 reporter mice). Note that mice in each of these experiments contained Cre-recombinase in select neurons, but the viral vector led to gene expression constitutively (independent of Cre-recombinase); this strategy allowed us to use mice from existing colonies without breeding additional mice for new experiments. After 3 weeks to allow for gene expression and anterograde labeling, the animals were perfused and processed for microscopy (see Schofield et al., 2025 for details). For the current study, we performed a similar experiment in 3 additional mice (2 male ChAT-Ai14 mice, 6-10 months old; 1 female VGAT-Cre mouse, 9 months old) to label projections from the AC to the NBIC. As described above for the retrograde experiments, these mice were bred to avoid the age-related hearing loss associated with the C57BL/6J background. For these experiments, AAV2-hSyn-EYFP (UNC Gene Therapy Vector Core) was injected into the right AC through a micropipette (30-45 μm inside diameter) attached to a Nanoliter Injector. Injections were made at 3 sites (100 nL/site) or 4 sites (50 nL/site) with injection rate = 2 nL/sec. Sites were located 4.25 mm lateral and 1.5 – 2.5 mm rostral to lambda.

### 2.2. Perfusion and tissue processing

Transcardial perfusion was used to fix the brain after sufficient time for transport of tracers or expression of fluorescent protein (4-7 days for retrograde transport; 3-5 weeks for viral experiments). Mice were deeply anesthetized with isoflurane prior to perfusion. Perfusion began with a brief rinse with Tyrode’s solution or phosphate-buffered saline followed by 50 mL of 4% paraformaldehyde in 0.1M phosphate buffer (PB, pH 7.4) or 10% formalin, followed by 50 mL of the same fixative containing 10% sucrose. Brains were stored overnight at 4°C in the fixative with 25% sucrose. The brain was then frozen and cut into three or four series of 40 µm thick transverse sections on a sliding microtome. In some cases, one series was stained for Nissl substance with NeuroTrace 640/660 (Molecular Probes, Cat. # N2483; 1% in PBS) or with antibodies against GAD (Millipore, mouse host, Cat#: MAB5406, RRID: AB_2278725) and GlyT2 (glycine transporter 2; guinea pig host, Synaptic Systems, Cat#: 139 103, RRID: AB_887864). These markers were visualized with AF750 goat anti-guinea pig (Abcam, AB175758) and AF647 donkey anti-mouse (Abcam AB175738) and used to distinguish subdivisions of the IC (Choy Buentello et al., 2015; Noftz et al.,2024). In some cases, the EYFP signal was enhanced using the primary antibody chicken anti-GFP (which recognizes EYFP; Molecular Probes, A10262) and secondary antibody AF488 goat anti-chicken (Molecular Probes A11039). Individual series were mounted onto gelatin-coated slides, air-dried, and coverslipped with DPX mountant (Sigma) or were placed in freezing buffer (25% glycerol/25% ethylene glycol in 0.1M PB) and stored at -20°C for later processing.

### 2.3. Data analysis and photography

Fluorescent structures were viewed with a Zeiss AxioImager Z2 microscope. Brain regions were identified by comparison with a mouse brain atlas (Paxinos and Franklin, 2019) and previous studies (superior olivary complex: Ollo and Schwartz, 1979; inferior colliculus: Choy Buentello et al., 2015; Noftz et al., 2024; TLCv: Saldaña et al., 2007; Schofield, 2026; cochlear nucleus: Beebe et al., 2023; thalamus: Lu et al., 2009; Patel et al., 2017). Cortical layers were distinguished with a Nissl stain on the same sections or by comparison with adjacent sections. Cortical areas were distinguished by careful alignment of cortical sections with corresponding sections in the Paxinos and Franklin (2019) atlas. We identified the NBIC as a wedge of tissue along the lateral surface of the midbrain similar to that described in earlier studies in cats (Moore and Goldberg, 1963, Morest and Oliver, 1984; Kudo et al., 1984). While it is common to distinguish a “brachium of the IC” (a fiber-rich zone along the lateral surface of the tissue) from a more medially located “nucleus of the brachium of the IC”, such a border was often difficult to identify. Our results from anterograde tracing experiments suggest that axons are more numerous laterally but may not form a clear boundary with a more medial nucleus. Moreover, retrograde tracing from the IC or the thalamus labels neurons throughout the area, i.e., all the way to the lateral surface, suggesting that the “nucleus” extends throughout this wedge of tissue (unpublished observations). For this reason, we identify the entire wedge as the “nucleus of the brachium of the IC” (NBIC) without distinguishing separate nuclear and fiber regions.

Sections containing retrogradely labeled neurons were viewed at high magnification (40x objective, NA 0.75). The locations of labeled neurons were plotted with a Neurolucida system (MBF Bioscience; RRID SCR_001775) attached to the microscope. Plots were imported into Adobe Illustrator CC (RRID SCR_010279) for preparation of figures. For the assessment of anterogradely labeled axons, the NBIC was observed at high magnification (40x objective, NA 0.75 or 63x, NA 1.4). Axonal swellings three or more times the diameter of the nearby axon were considered boutons representing likely sites of synapses.

Images of fluorescent structures were obtained with a Hamamatsu Orca camera mounted on a Zeiss AxioImager Z2 microscope controlled by Zeiss software (Zen Version 3.8). Wide field illumination was used for imaging at lower magnifications (5x-20x). High magnification images were taken with a 40x dry objective or 63x oil-immersion objective and widefield illumination or structured illumination (Zeiss Apotome 3) with optical sectioning (slice depth was optimized by Zen software). Zen software was used for deconvolution of selected images and to produce maximum projection views of image stacks which were then exported as TIFF files. Adobe Photoshop CC (RRID SCR_014199) was used to colorize and label images, for global adjustment of brightness and contrast, and for merging fluorescent channels. Image panels were imported into Adobe Illustrator CC (RRID SCR_010279) for labeling and arranging multiple images.

## 3 RESULTS

We used fluorescent retrograde tracers to identify regions that project to the NBIC. The results revealed projections to the NBIC from a large number of areas throughout the brain. We describe first the labeled cells in regions considered to be parts of the central auditory pathways. Some of these regions send many axons through the brachium of the IC, raising a concern that the retrograde experiments may have labeled cells in these regions via uptake of the tracer by axons of passage. To address this issue, we used anterograde tracing from neurons labeled via virally-mediated gene expression to confirm that axons from several areas exhibit terminal branching and boutons in the NBIC. We then describe the distribution of retrogradely labeled cells in non-auditory regions, which include numerous regions associated with navigation, orientation, stress and defensive behaviors.

### 3.1 Retrograde tracing identifies many auditory areas that project to the NBIC

#### 3.1.1 Retrograde tracer deposits were confined to the NBIC

**Figure 1** shows representative examples of deposits of red or green RetroBeads in the NBIC and neurons retrogradely labeled by each tracer. The following description is based on results from seven mice in which the tracers were confined to the NBIC (**Fig. 1E**). Across cases, these deposits covered much of the medial-lateral and dorso-ventral span of the NBIC. In all cases the deposits were located approximately midway along the rostro-caudal axis of the NBIC. Larger deposits of tracer generally labeled more cells but otherwise the results were similar across cases. Results from a representative RB deposit (case UM-M12) are presented below.

**Figure 1.**
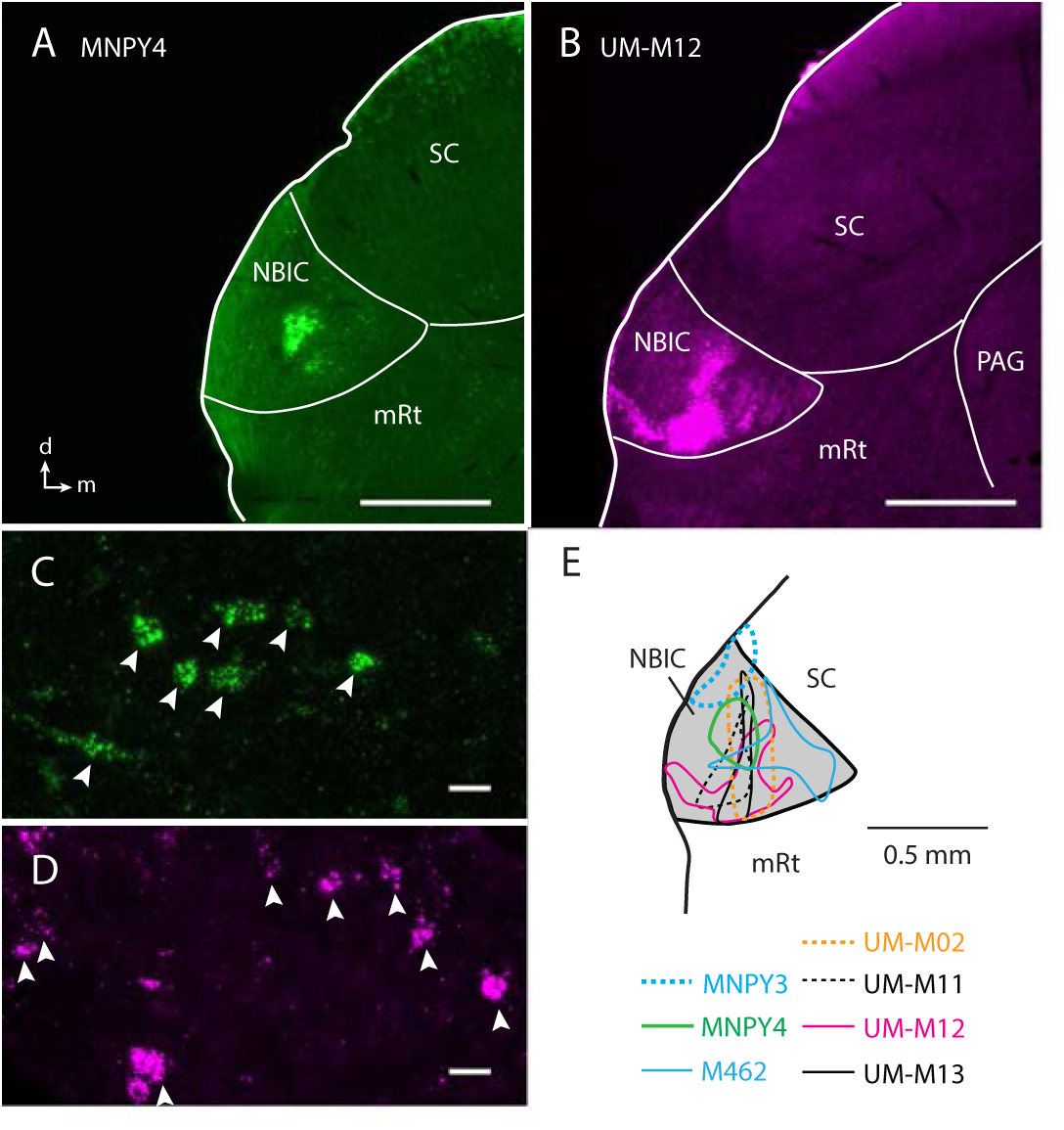
Retrograde tracer deposits were centered in the NBIC. **A, B**. Photomicrographs through the centers of tracer deposits in the NBIC. **A**. Deposit of green RetroBeads (GB) in Case MNPY4. Scale bar = 0.5 mm. **B**. Deposit of red RetroBeads (RB) in the case UM-M12. Scale bar = 0.5 mm. **C, D**. Both GB and RB labeled neurons by retrograde transport. Photomicrographs show labeled neurons in the inferior colliculus (arrowheads) following injections of GB (C) or RB (D). Scale bars = 20 μm. **E**. Summary diagram showing the locations of tracer deposits confined to the NBIC in seven of the cases reported here. Individual case ID labels are indicated in the legend. mRt – midbrain reticular formation; NBIC – nucleus of the brachium of the inferior colliculus; PAG – periaqueductal gray; SC – superior colliculus.

#### 3.1.2 Retrograde labeling in the midbrain

Many labeled neurons were located in the NBIC ipsilateral to the tracer deposit and a smaller number were located in the contralateral NBIC (**Fig. 2**). On both sides the labeled cells were present throughout the full rostro-caudal extent of the nucleus but were most numerous at the level of the tracer deposit.

**Figure 2.**
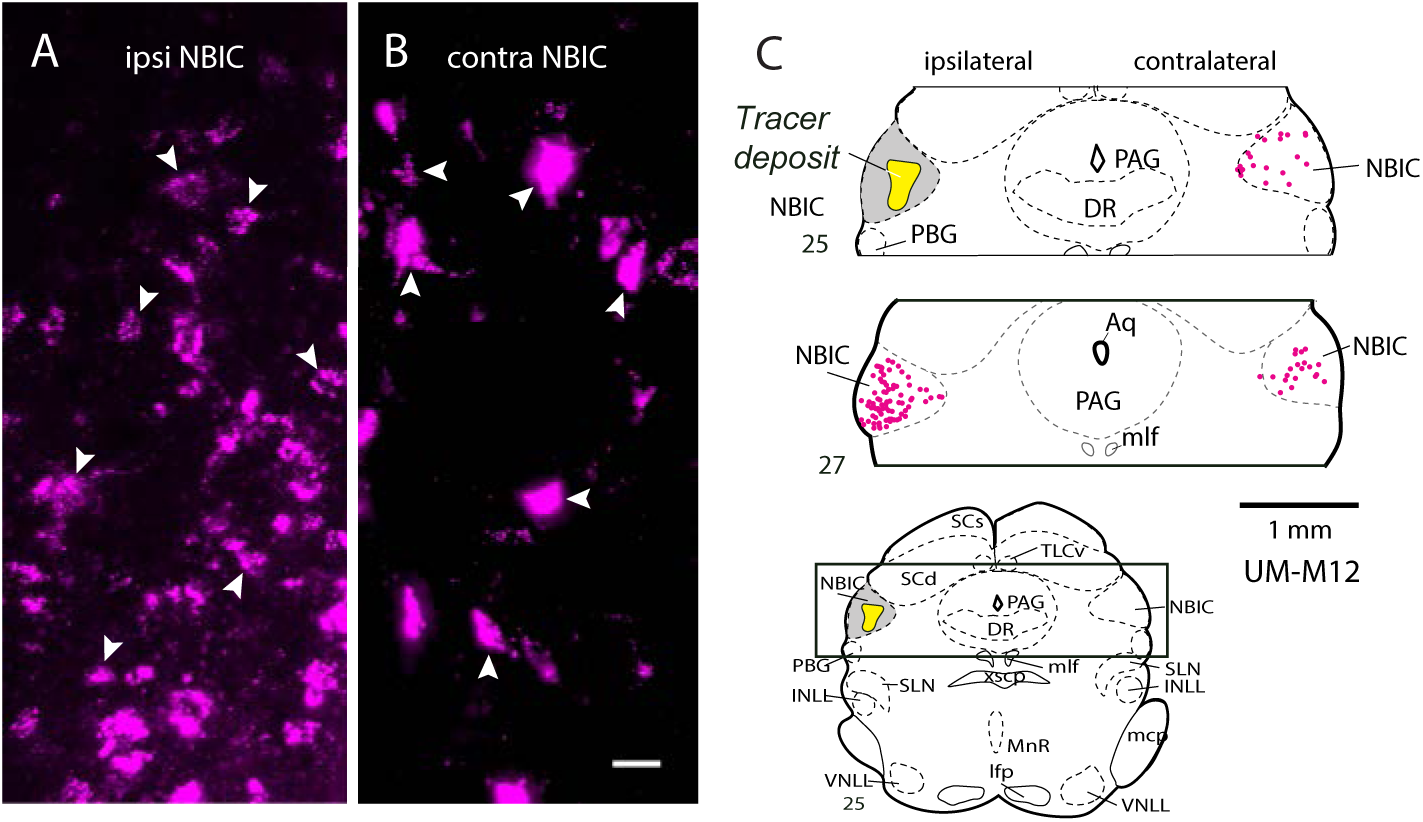
The NBIC receives input from neurons throughout the ipsilateral and contralateral NBIC. **A,B.** Photographs of retrogradely labeled neurons in the NBIC ipsilateral (**A**, “ipsi”) and contralateral (**B**, “contra”) to the tracer deposit in the NBIC. **C.** Plots showing the location of the tracer deposit (purple) in one NBIC, and the distribution of labeled neurons in two coronal sections (magenta circles) through the NBIC (see lower panel for orientation). Note that labeled neurons in the area adjacent to the tracer deposit (gray shading) were not plotted due to uncertainty about whether the labeling resulted from retrograde transport versus direct uptake at the deposit site. Scale bar = 20 μm. Aq – cerebral aqueduct; DR – dorsal raphe nucleus; INLL – intermediate nucleus of the lateral lemniscus; lfp – longitudinal fasciculus of the pons; mcp – middle cerebellar peduncle; mlf – medial longitudinal fasciculus; MnR – median raphe nucleus; NBIC – nucleus of the brachium of the IC; PAG – periaqueductal gray; PBG – parabigeminal nucleus; SCd – deep layers of superior colliculus; SCs – superficial layers of superior colliculus; SLN – semilunar nucleus; TLCv – ventral tectal longitudinal column; VNLL – ventral nucleus of the lateral lemniscus; xscp – decussation of the superior cerebellar peduncle.

The IC typically contained a massive number of retrogradely-labeled neurons. **Figure 3** shows labeled neurons bilaterally in each of the major IC subdivisions, including the dorsal cortex (ICd; **Fig. 3A, B**), the lateral cortex (IClc; **Fig. 3C, D**) and the central nucleus (ICc; **Fig. 3E, F**). The ventral tectal longitudinal column (TLCv), located dorsomedially in the IC, also contained labeled neurons bilaterally (**Fig 3. G, H**). In each area of the IC, the majority of labeled cells were located ipsilaterally, where they were most numerous in the ICd and IClc but were also present throughout the ICc (**Fig. 3I**). A similar distribution was present in the contralateral IC, albeit with far fewer total neurons.

**Figure 3.**
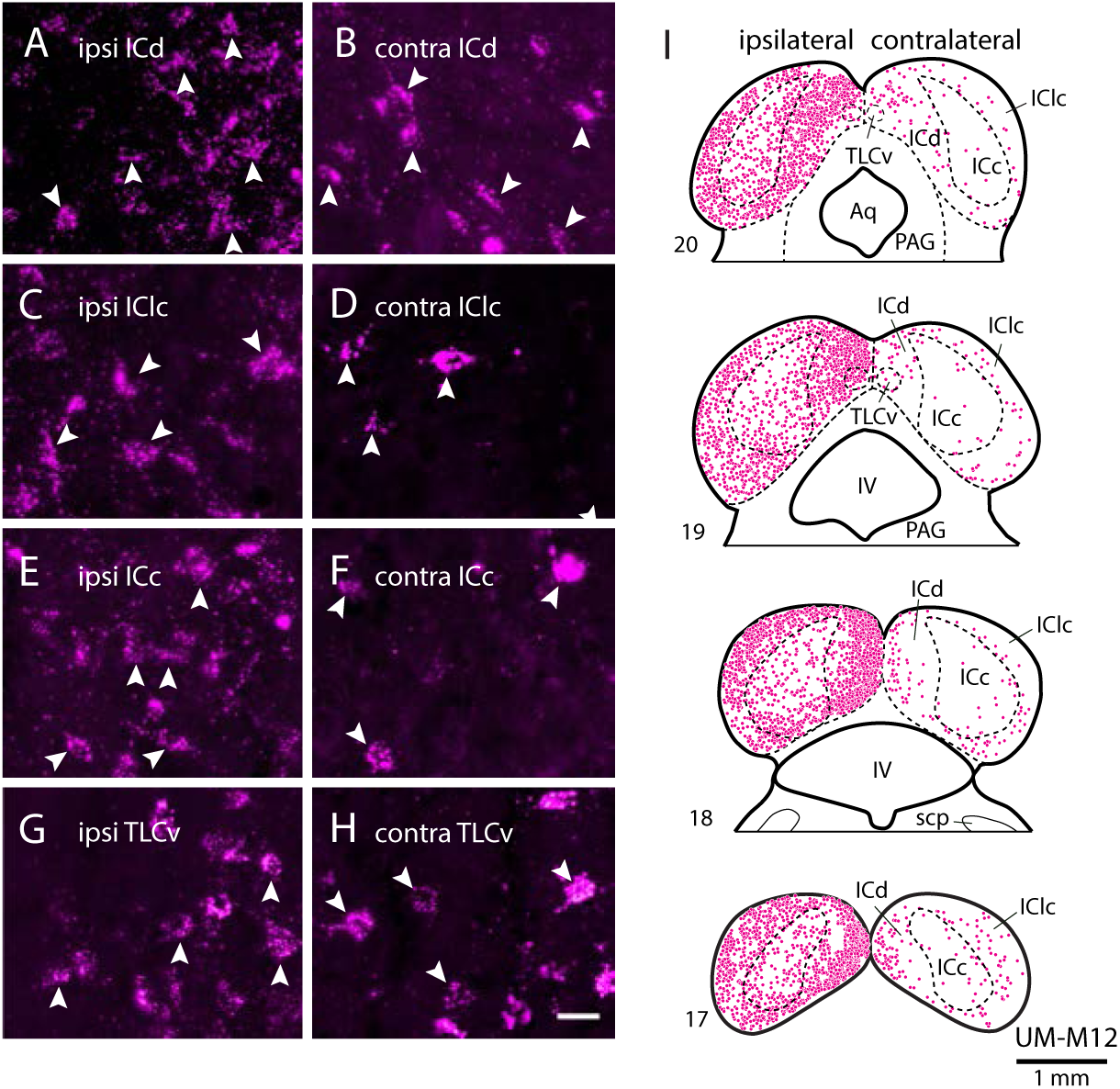
Many neurons in the IC project to the NBIC. **A-F.** RB-labeled cells were present bilaterally in each major subdivision of the IC. **A, B**. Labeled cells in the ipsilateral (“ipsi”) and contralateral (“contra”) IC dorsal cortex (ICd). **C, D**. Labeled cells in the ipsilateral and contralateral IC lateral cortex (IClc). **E, F**. Labeled cells in the ipsilateral and contralateral IC central nucleus (ICc). **G, H**. Labeled cells in the ipsilateral and contralateral ventral tectal longitudinal column (TLCv). For all micrographs, arrowheads show examples of some of the labeled cells. Scale bar = 20 μm. **I.** A series of plots of RB-labeled cells (magenta symbols) in transverse sections through the IC after an injection of RB into the NBIC (UM-M12). In this and subsequent figures, each magenta dot represents a retrogradely labeled neuron. Sections are arranged from rostral (top) to caudal (bottom) and are spaced 120 μm apart. Aq – cerebral aqueduct; contra – contralateral; ipsi – ipsilateral; IV – fourth ventricle; PAG – periaqueductal gray; scp – superior cerebellar peduncle.

#### 3.1.3 Retrograde labeling in the hindbrain

##### 3.1.3.1 Lemniscal region

Auditory nuclei in the hindbrain have not been identified previously as sources of input to the NBIC, but our results revealed many retrogradely labeled neurons within this region. These neurons were present bilaterally with an ipsilateral bias. Dorsally, labeled neurons were present in the dorsal nucleus of the lateral lemniscus (DNLL) and in the sagulum, which lies dorsal and lateral to the DNLL (**Fig. 4A, B**). A heavy concentration of neurons was present just ventral to the DNLL in the recently described semilunar nucleus (SLN; **Fig. 4C, D**; cf. Gómez-Martínez et al., 2023). More ventrally, labeled neurons were present in the intermediate and ventral nuclei of the lateral lemniscus (INLL and VNLL, respectively; **Fig. 4E, F**) and the paralemniscal area (PL), which lies medial and rostral to the INLL and VNLL. On the contralateral side of the brain, labeled neurons were fewer in number but were otherwise distributed in a similar pattern among the lemniscal nuclei (**Fig. 4G**).

**Figure 4.**
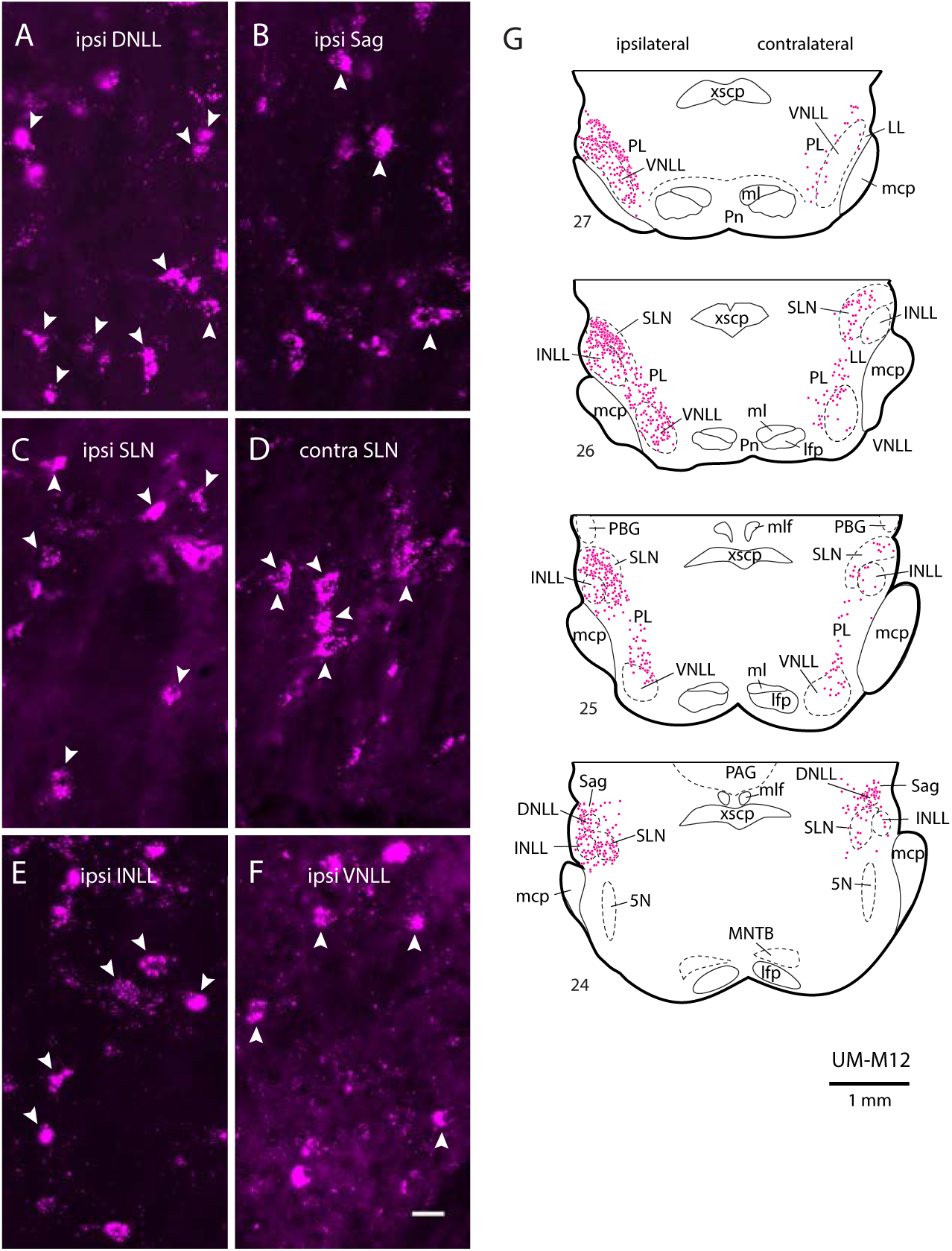
Nuclei of the lateral lemniscus and adjacent nuclei project to the NBIC. **A-F**. Photomicrographs show examples of RB-labeled cells (arrowheads) in various nuclei: **A**. the ipsilateral dorsal nucleus of the lateral lemniscus (DNLL); **B**. ipsilateral sagulum (Sag); **C**. ipsilateral semilunar nucleus (SLN); **D**. contralateral SLN; **E**. ipsilateral intermediate nucleus of the lateral lemniscus (INLL); and **F**. ipsilateral ventral nucleus of the lateral lemniscus (VNLL). Scale bar = 20 μm. **G.** A series of plots of RB-labeled cells (magenta symbols) in transverse sections through the lateral lemniscus after an injection of RB into the NBIC (UM-M12). Sections are arranged from rostral (top) to caudal (bottom) and are spaced 120 μm apart. lfp – longitudinal fasciculus of the pons; LL – lateral lemniscus; mcp – middle cerebellar peduncle; ml – medial lemniscus; mlf – medial longitudinal fasciculus; MNTB – medial nucleus of the trapezoid body; PAG – periaqueductal gray; PBG – parabigeminal nucleus; PL – paralemniscal area; Pn – pontine nuclei; scp – superior cerebellar peduncle; xscp – decussation of the scp; 5M – trigeminal motor nucleus.

##### 3.1.3.2 Retrograde labeling in the SOC

The superior olivary complex (SOC) also contained retrogradely labeled neurons bilaterally. **Figure 5** shows RB-labeled neurons in the lateral superior olivary nucleus (LSO), superior paraolivary nucleus (SPN) and ventral nucleus of the trapezoid body (VNTB). These nuclei displayed distinctly different patterns of labeling on the two sides of the brain. Ipsilateral to the tracer deposit, labeled neurons were particularly numerous in the SPN (**Fig. 5E**). Additional neurons were labeled in the LSO and VNTB. Contralaterally, labeled neurons were most numerous in the LSO, with fewer neurons in the SPN and VNTB (**Fig. 5E**). On both sides of the brain, a small number of labeled neurons were present in the peri-LSO region and the dorsal periolivary region (i.e., dorsal to the SPN). Labeled neurons were not observed in the medial or lateral nuclei of the trapezoid body.

**Figure 5.**
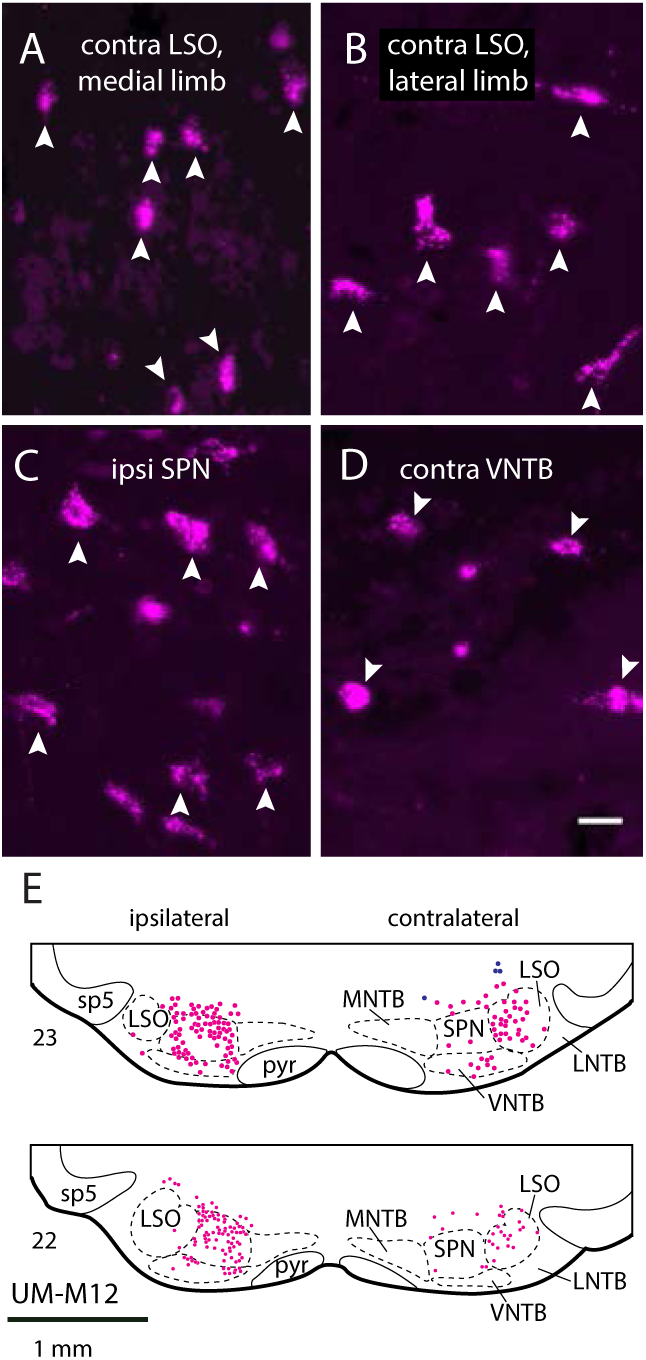
Projections to the NBIC originate bilaterally from the superior olivary complex (SOC). **A-D.** Photomicrographs show examples of RB-labeled cells in the medial and lateral limbs of the lateral superior olivary nucleus (LSO, **A, B**), the ipsilateral superior paraolivary nucleus (SPN, **C**) and the ventral nucleus of the trapezoid body (VNTB, **D**). Arrowheads show examples of some of the labeled cells. Scale bar = 20 μm. **E**. Plots of RB-labeled cells (magenta symbols) in transverse sections through the SOC. Sections are arranged from rostral (top) to caudal (bottom) and are spaced 120 μm apart. LNTB – lateral nucleus of the trapezoid body; MNTB – medial nucleus of the trapezoid body; pyr – medullary pyramid; sp5 – spinal trigeminal tract.

##### 3.1.3.3 Retrograde labeling in the CN

Retrogradely-labeled cells were present in both the dorsal and ventral cochlear nucleus (**Fig. 6**). In all cases these cells were limited to the side contralateral to the tracer deposit in the NBIC. The dorsal cochlear nucleus typically contained more labeled neurons than the ventral cochlear nucleus. Within the dorsal cochlear nucleus, labeled cells were most common in the deep layer (**Fig. 6B**), but they also occurred in the fusiform cell layer where the labeling of the somas and proximal dendrites suggest that at least some cells were fusiform cells (**Fig. 6A**). In the ventral cochlear nucleus, labeled cells were present in the posterior division (PVCN) and, less frequently, in the anterior division (AVCN). Some of these labeled cells were located in the magnocellular (central) parts of the ventral cochlear nucleus, but most were small cells located along the medial and lateral borders of the nucleus (**Fig. 6G**). The retrograde label was typically restricted to the soma so it was difficult to ascertain the morphological cell type, but the somatic morphology and the locations of the cells in the ventral cochlear nucleus suggest most were members of the stellate (i.e., multipolar) class, including small cells along the nuclear margins.

**Figure 6.**
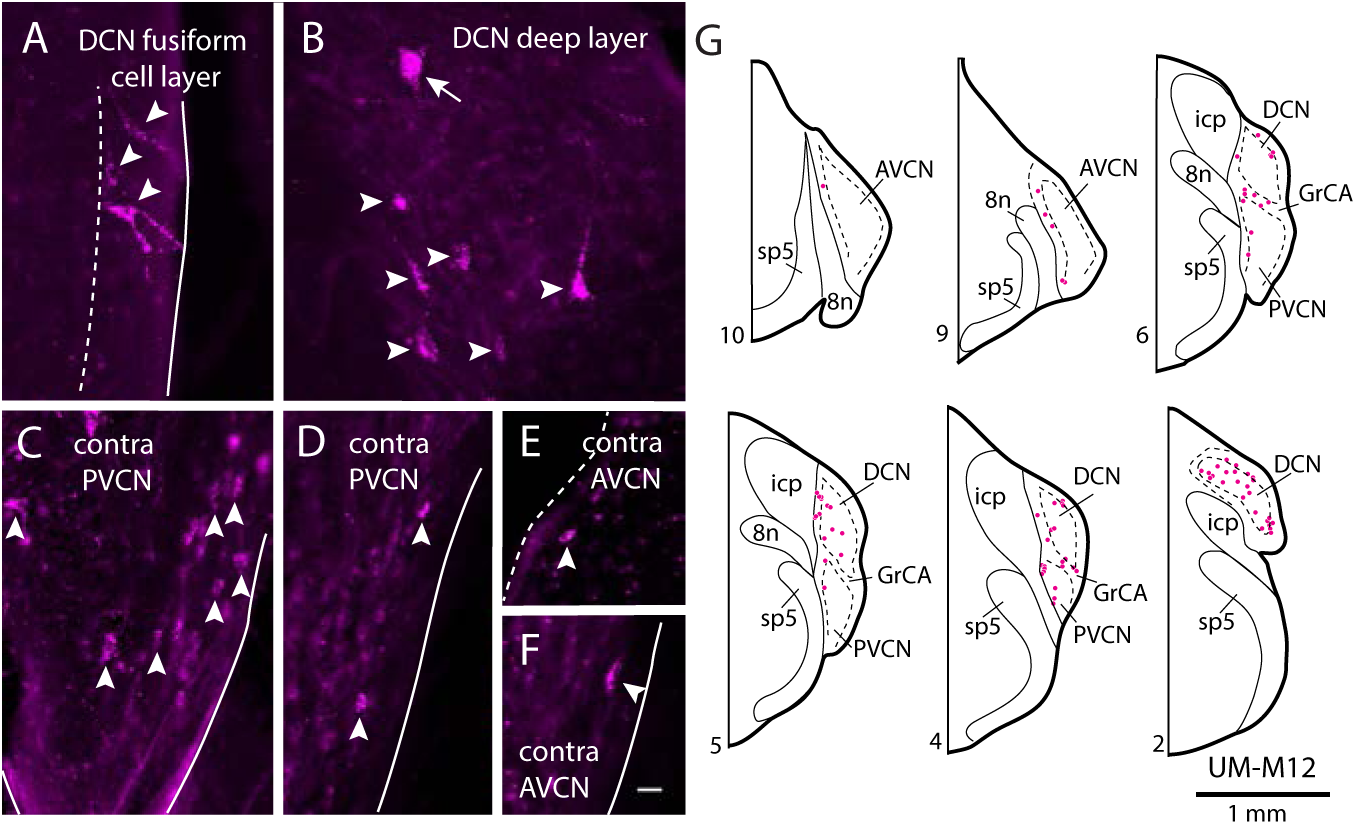
A variety of cell types in the dorsal cochlear nucleus (DCN) and ventral cochlear nucleus (VCN) were labeled contralateral to the retrograde tracer deposit in the NBIC. **A, B.** RB-labeled neurons in the DCN included cells in the fusiform cell layer (**A**) and in the deep layer (**B**). Arrowheads show examples of some of the labeled cells. A small number of the cells in the deep layer appeared to belong to the giant cell class (arrow). White line in A indicates surface of the brain; dashed line indicates internal border of fusiform cell layer. **D-F**. Additional RB-labeled cells were present in the posterior ventral cochlear nucleus (PVCN, **C, D**) and in the anterior ventral cochlear nucleus (AVCN, **E, F**). Solid white lines indicate brain surface; dashed white line indicates medial border of VCN. Scale bar = 20 μm. **G.** A series of plots of RB-labeled cells (magenta symbols) in transverse sections through the cochlear nucleus after an injection of RB into the contralateral NBIC (UM-M12). Sections are arranged from rostral (top left) to caudal (bottom right). Sections are not evenly spaced but were chosen to highlight labeled cell locations. Section numbers indicate their order in an every-third series; distance between sections can be calculated by multiplying the difference in section number by 120 μm. GrCA – granule cell area; icp – inferior cerebellar peduncle; sp5 – spinal trigeminal tract; 8n – eighth nerve.

#### 3.1.4 Retrograde labeling in the forebrain

Retrogradely labeled neurons were numerous in the medial geniculate nucleus and adjoining auditory areas of the thalamus. They were present bilaterally with the majority located ipsilateral to the tracer deposit. The ventral division of the medial geniculate nucleus (MGv) contained almost no labeled cells but labeled neurons were numerous in the dorsal nucleus (MGd), suprageniculate nucleus (MGsg) and medial nucleus (MGm)(**Fig. 7**). Additional labeled neurons were present ventral and medial to the MG, occupying the peripeduncular nucleus (PP) and the posterior intralaminar nucleus (PIN).

**Figure 7.**
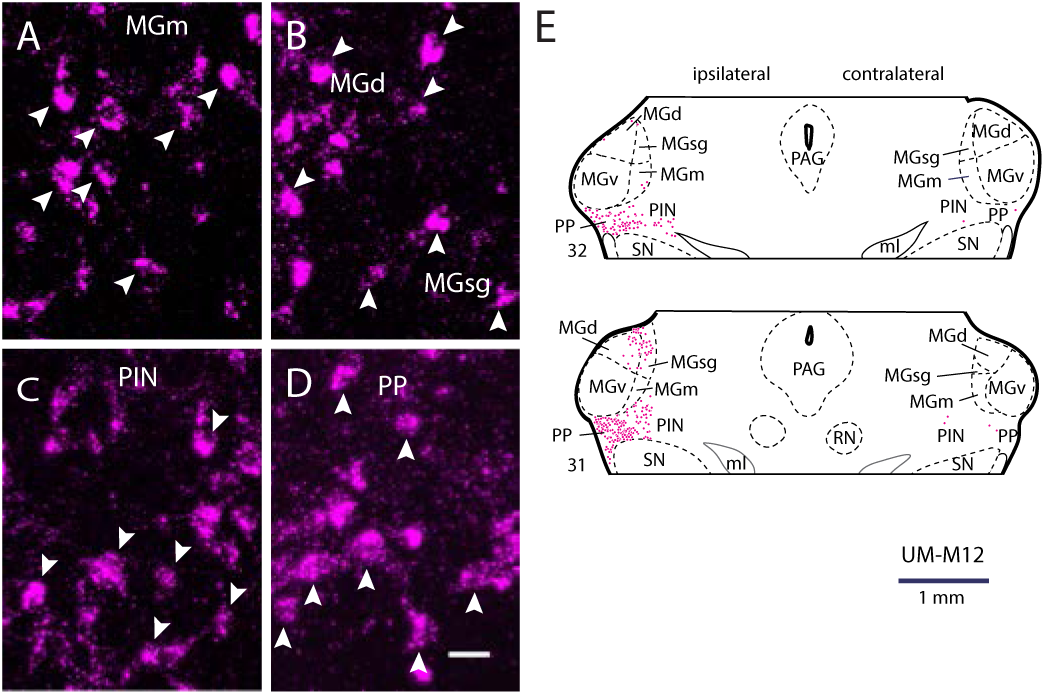
Multiple nuclei in the auditory thalamus project to the NBIC. **A-D**. RB-labeled neurons in the thalamus ipsilateral to the deposit of retrograde tracer in the NBIC. Arrowheads show examples of some of the labeled cells. **A**. Labeled neurons in the medial division of the medial geniculate nucleus (MGm). **B**. Labeled neurons in two subdivisions of the MG, including the dorsal division (MGd) and suprageniculate division (MGsg). **C**. Labeled neurons in the posterior intralaminar nucleus (PIN). **D**. Labeled neurons in the peripeduncular nucleus (PP). Scale bar = 20 μm. **E**. Plots of RB-labeled cells (magenta symbols) in transverse sections through the thalamus after an injection of RB into the NBIC (UM-M12). Sections are arranged from rostral (top) to caudal (bottom) and are spaced 120 μm apart. MGd, m, sg, v – dorsal, medial, suprageniculate or ventral division of the medial geniculate nucleus; ml – medial lemniscus; PAG – periaqueductal gray; PIN – posterior intralaminar nucleus; PP – peripeduncular nucleus; RN – red nucleus; SN – substantia nigra.

Labeled neurons were also numerous in the cerebral cortex, where they occupied a wide expanse of temporal cortex. **Figure 8** shows labeled neurons in the cerebral cortex ipsilateral to the tracer deposit in the NBIC. The labeled neurons were most numerous in layer V but were also present in the deeper part of layer VI. Only a few labeled neurons were located contralaterally, where they occupied layer V. The majority of neurons were distributed across auditory cortical areas, including primary auditory cortex (Au1), dorsal and ventral secondary auditory cortex (AuD and AuV) and the temporal association cortex (TeA)(Paxinos and Franklin, 2019). Labeled neurons in other cortical areas will be described below.

**Figure 8.**
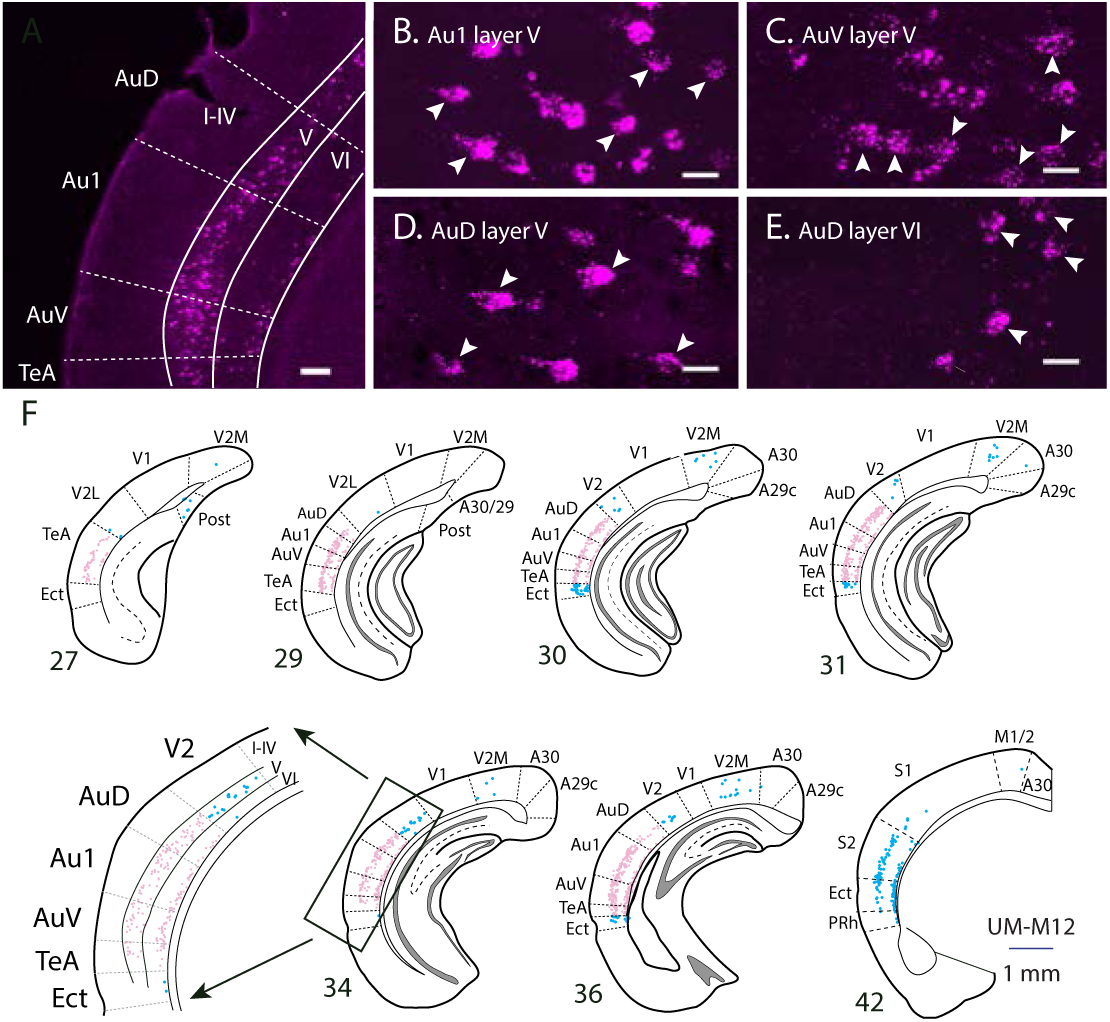
Neurons in layers V and VI of auditory cortex project to the NBIC. **A.** Photograph of a transverse section through auditory cortex ipsilateral to a deposit of RetroBeads in the NBIC. RB-labeled cells were present in both layers V and VI. **B-D.** Labeled layer V neurons in auditory cortical areas Au1 (B), AuV (C) and AuD (D). **E.** Labeled layer VI neurons in area AuD. Arrowheads show examples of some of the labeled cells. Scale bar = 100 μm for A; 20 μm for B-E. **F**. A series of plots of RB-labeled cells in transverse sections through the ipsilateral cerebral cortex after an injection of RB into the NBIC. Labeled cells are shown in auditory cortical areas (magenta symbols) and in other cortical areas (blue symbols). Sections are numbered from caudal (top left) to rostral (bottom right); sequential numbers are spaced 120 μm apart. A29c, A30 – cingulate cortical areas; Au1 – primary auditory cortex; AuD, AuV – secondary auditory cortex, dorsal and ventral; Ect – ectorhinal cortex; M1/2 – primary and secondary motor cortex; Post – postsubiculum; PrH – perirhinal cortex; S1, S2 – primary and secondary somatosensory cortex; TeA – temporal association cortex; V1 – primary visual cortex; V2L, V2M – secondary visual cortex, lateral and medial areas; I-IV – cortical layers I-IV; V, VI – cortical layers V and VI.

### 3.2 Anterograde tracing confirms numerous projections to the NBIC

A concern with any retrograde tracer experiment is the possibility of labeling cells whose axons traverse the tracer deposit but do not terminate there. This is a particular concern when the target area includes a major fiber bundle such as the brachium of the IC. We used RetroBeads in our experiments because these tracers are considered relatively immune to labeling fibers of passage (Katz et al., 1984; Schofield, 2008). A number of auditory areas that contained labeled cells in the retrograde experiments are known to send axons through the brachium, including the auditory cortex, inferior colliculus and superior olivary complex. We used anterograde labeling of axons following virally-mediated expression of fluorescent proteins to confirm projections from each of these areas to the NBIC.

**Figure 9** shows results from three separate anterograde experiments. In the first experiment, we labeled neurons in the AC (**Fig. 9A**). Labeled axons were numerous in the ipsilateral NBIC. These axons gave rise to many boutons, both along the course of the axons and among terminal arbors (**Fig. 9B, C**). The contralateral NBIC contained only a few isolated axons (not shown), consistent with minimal contralateral labeling observed in the retrograde experiments.

**Figure 9.**
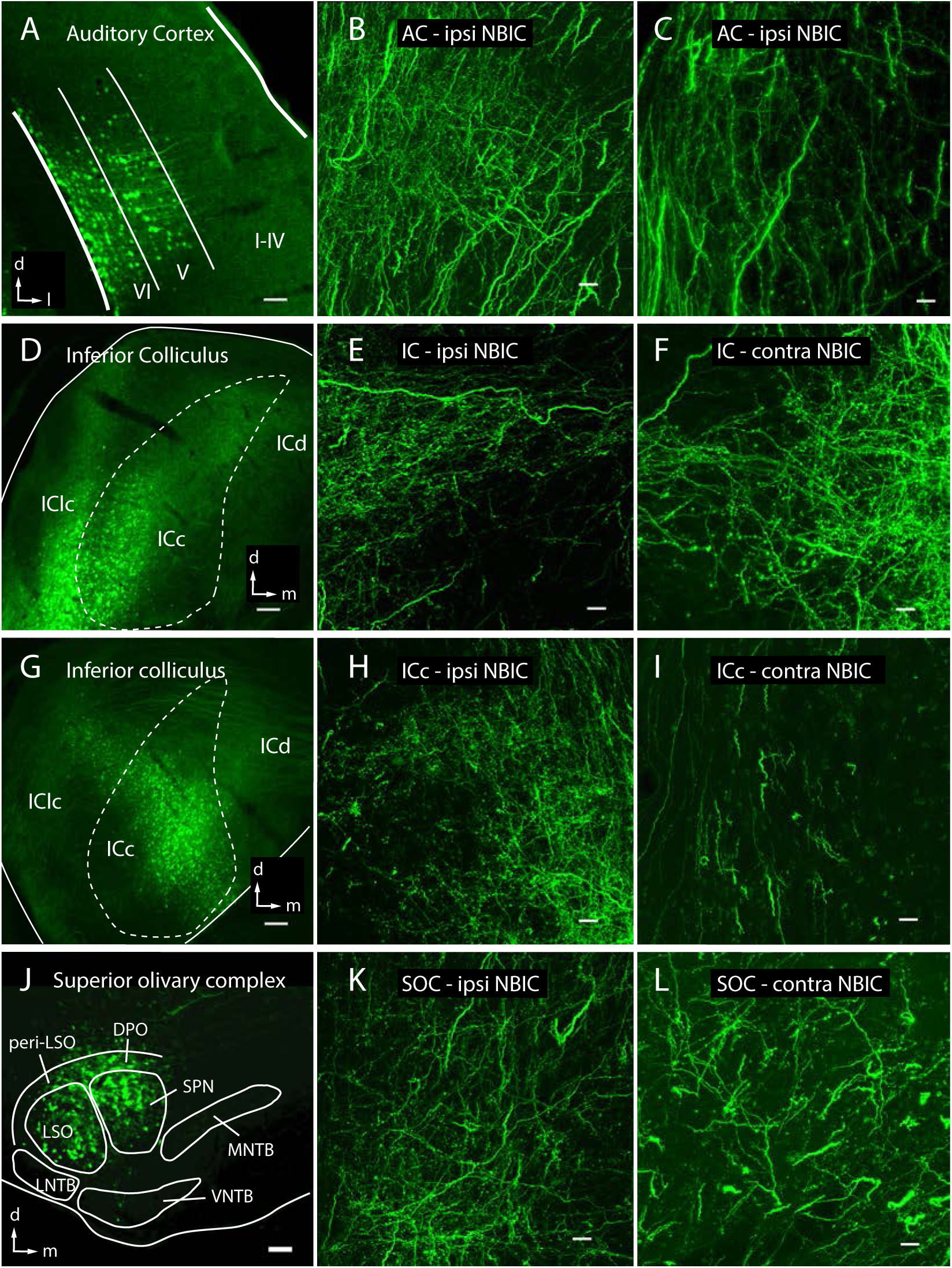
Anterograde labeling confirms axon terminations in the NBIC from the auditory cortex (**A-C**), inferior colliculus (**D-I**) and superior olivary complex (**J-L**). **A**. Auditory cortical cells were labeled by injection of AAV leading to constitutive expression of EYFP. The photomicrograph shows cells labeled in AC layers V and VI. Case M485. Scale bar = 100 μm. **B, C**. Representative examples of labeled cortical axons and boutons in the NBIC ipsilateral to the labeled cells in the AC. Scale bars = 20 μm. **D**. Photomicrograph showing EYFP-labeled neurons in the IC lateral cortex (IClc) and the IC central nucleus (ICc) after viral deposit in the IC. No cells were labeled in the IC dorsal cortex (ICd). Case M274. Scale bar = 100 μm. **E, F**. Labeled axons and boutons in the ipsilateral NBIC (**E**) and contralateral NBIC (**F**) resulting from the viral deposit represented in panel D. Scale bars = 20 μm. **G**. Photomicrograph showing labeled neurons in a case in which labeled neurons were confined to the IC central nucleus (ICc). Case M480. Scale bar = 100 μm. **H, I**. Labeled axons and boutons in the ipsilateral NBIC (**H**) and contralateral NBIC (**I**) resulting from the labeled neurons in the ICc (shown in panel G). Scale bars = 20 μm. **J**. EYFP-labeled neurons in the superior olivary complex (SOC). Labeled neurons were most numerous in the lateral superior olivary nucleus (LSO) and superior paraolivary nucleus (SPN). Case M476. Scale bar = 100 μm. **K, L**. Labeled superior olivary axons and boutons in the ipsilateral NBIC (**K**) and contralateral NBIC (**L**) resulting from the viral deposit represented in panel J. Scale bars = 20 μm. I-IV,V,VI – cortical layers; AC – auditory cortex; DPO – dorsal periolivary nucleus; LNTB – lateral nucleus of the trapezoid body; MNTB – medial nucleus of the trapezoid body; VNTB – ventral nucleus of the trapezoid body. The image in panel J was previously published as *Figure 7A* in Schofield et al., 2025.

The retrograde experiments labeled many neurons in the ipsilateral IC, with the majority located in ICd and IClc and additional neurons located in the ICc. Our second anterograde experiment labeled neurons in the IC. **Figure 9D** shows labeling of neurons in the lateral IC, including neurons in the IClc and lateral part of the ICc. This experiment labeled axons and boutons in both the ipsilateral NBIC (**Fig. 9E**) and the contralateral NBIC (**Fig. 9F**). In a separate experiment, a smaller deposit of viral vector labeled fewer IC neurons which were entirely confined to the ICc (**Fig. 9G**). Labeled axons in this case were numerous in the ipsilateral NBIC, where boutons were also plentiful (**Fig. 9H**). The contralateral NBIC contained only sparse labeled axons with very few boutons (**Fig 9I**).

Our third series of anterograde experiments labeled neurons in the SOC. The retrograde experiments indicated projections from several SOC nuclei, with labeled cells most numerous in the lateral superior olivary nucleus (LSO) and superior paraolivary nucleus (SPN). **Figure 9J** shows neurons labeled by viral injection into the SOC. In this case, neurons were labeled primarily in the LSO and SPN, with additional cells labeled in the peri-LSO region and the dorsal periolivary nucleus (dorsal to the SPN) as well as a small number of neurons in the adjacent reticular formation. This experiment labeled axons and boutons in the ipsilateral NBIC (**Fig. 9K**) and in the contralateral NBIC (**Fig. 9L**).

### 3.3 Non-auditory inputs to the NBIC arise from many areas

Labeled neurons were present in many non-auditory areas extending from the caudal medulla to the cerebral cortex. **Figure 10** shows the distribution of retrogradely labeled cells throughout the subcortical areas. Labeled cells within the auditory pathway (described above) are indicated with magenta symbols and labeled cells outside the auditory areas are indicated in blue symbols. Retrogradely labeled neurons were also present in non-auditory areas of the neocortex. These cells will be described below; their distribution is included in **Figure 8** (blue symbols). To facilitate discussion of the many non-auditory areas, we describe them in groups that previous studies have associated with specific functions.

**Figure 10.**
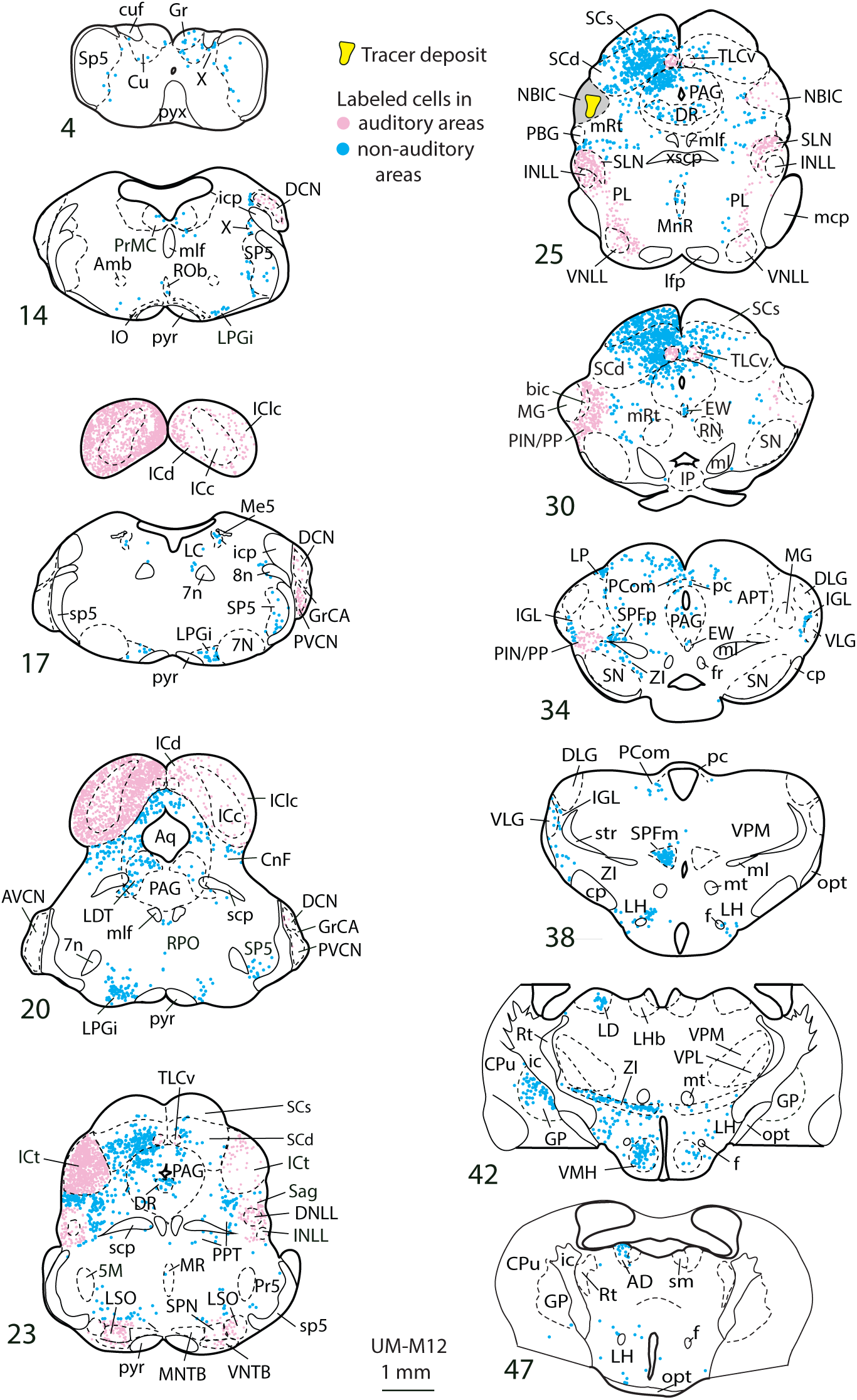
Neurons that project to the NBIC are distributed widely among many subcortical regions. The locations of retrogradely labeled cells are shown in a series of plots in transverse sections through the brain after an injection of RB into the left NBIC (purple shading, *section 25*). Labeled cells are shown in auditory areas (magenta symbols) and in other areas (blue symbols). Each symbol represents a single neuron. Sections are numbered from caudal to rostral; sequential numbers are spaced 120 μm apart.

#### 3.3.1 Other (non-auditory) sensory inputs

Deposit of retrograde tracer into the NBIC labeled neurons in several areas associated with somatosensory and visual sensory systems (**Fig. 11**). Somatosensory areas included the cuneate nucleus, the spinal trigeminal nucleus and nucleus X (**Fig. 11A-C**; **Fig. 10, sections 4-20).** Labeled cells in the cuneate nucleus were located bilaterally with a contralateral predominance. The other two brainstem nuclei had nearly all labeled cells located contralateral to the tracer deposit. Labeled neurons were also present in layers Vand VI of the ipsilateral somatosensory cortex (**Fig. 11D**; **Fig. 8, section 42)**. These cells were most numerous in secondary somatosensory cortex but were also present in primary somatosensory cortex. In the visual system, cells were located in several areas. We focus here on labeling in areas associated with the image-forming parts of the system, i.e., the superficial superior colliculus and the visual cortex. Many neurons were located in the superficial layer of the superior colliculus; these were restricted to the ipsilateral side (**Fig. 11E**; **Fig. 10, sections 23-30**). A smaller number of cells was located in secondary visual cortical areas ipsilateral to the tracer deposit (**Fig. 11F**; **Fig. 8, sections 27-36**).

**Figure 11.**
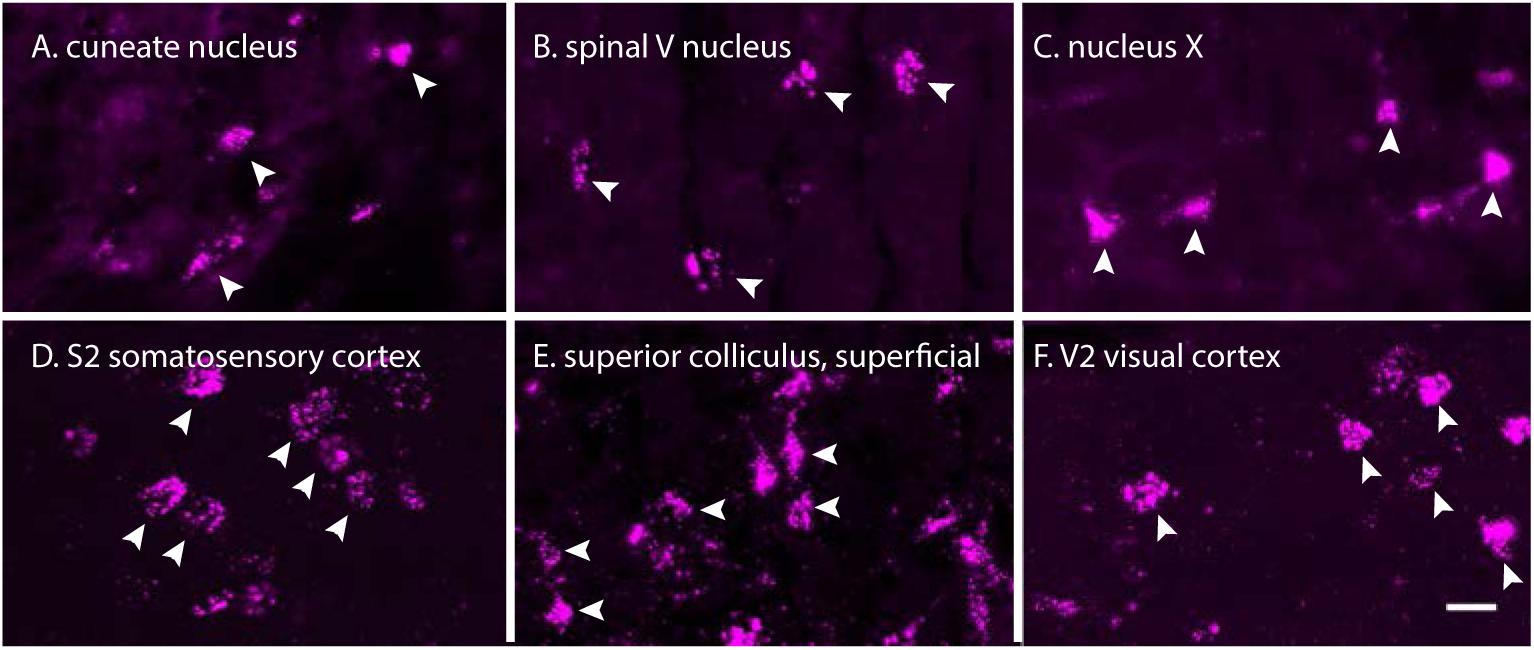
Somatosensory and visual sensory neurons project to the NBIC. **A-D.** Photographs of retrogradely labeled neurons (arrowheads) in the cuneate nucleus (**A**), spinal V nucleus (**B**), nucleus X (**C**) and in layer V of secondary somatosensory cortex (**D**). **E-F.** Retrogradely labeled neurons in the superficial layers of the superior colliculus (**E**) and layer V of the secondary visual cortex (**F**). Scale bar = 20 μm.

#### 3.3.2 Inputs from modulatory systems

Retrogradely labeled neurons were present in numerous areas that contain classic neuromodulators known to innervate auditory nuclei (rev. by Schofield and Hurley, 2018). Labeled neurons were present in the pedunculopontine tegmental nucleus and the laterodorsal tegmental nucleus, two nuclei that provide cholinergic innervation throughout much of the brainstem and thalamus (**Fig. 12A; B; Fig. 10, sections 20, 23)**. Labeled neurons were also located in the locus coeruleus, the primary source of noradrenergic innervation of the central nervous system (**Fig. 12C**; **Fig. 10, section 17**). Labeled neurons were present in multiple nuclei associated with serotonin innervation of the brainstem, including raphe pontis (**Fig. 12D**) as well as the dorsal and median raphe and raphe obscurus (**Fig. 10, sections 14, 20-25**). Two additional areas have been associated with modulatory inputs to auditory nuclei. The parvocellular part of the subparafascicular nucleus (SPFp) is the source of dopaminergic innervation of several brainstem auditory nuclei (Nevue et al., 2016a, b). Retrogradely labeled neurons were plentiful in the ipsilateral SPFp after tracer deposit in the NBIC (**Fig. 12E**; **Fig. 10, section 34**). The lateral paragigantocellular nucleus (LPGi) is a source of cholinergic innervation of several auditory nuclei (Beebe et al., 2021, 2023; Noftz et al., 2024). The LPGi contained labeled neurons after tracer deposit in the NBIC (**Fig. 12F**; **Fig. 10, sections 14-20**).

**Figure 12.**
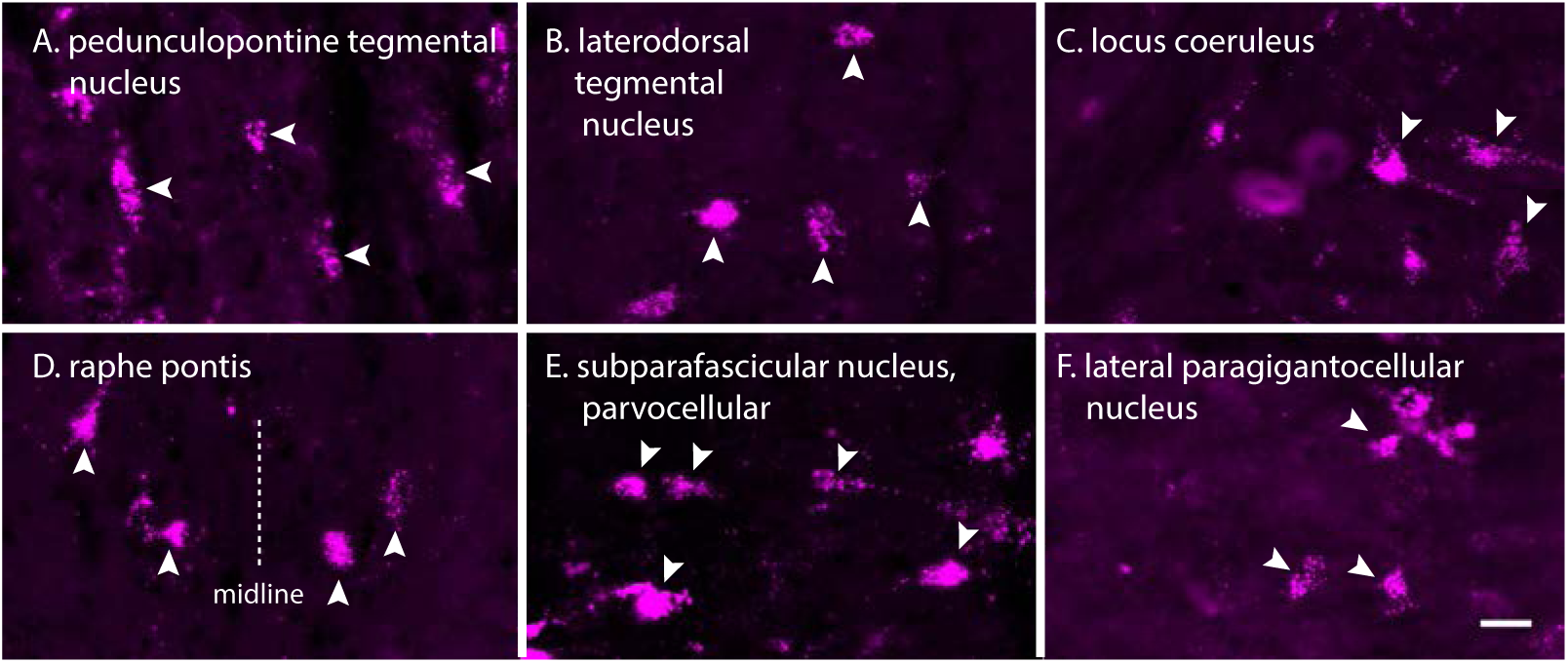
Multiple modulatory systems project to the NBIC. Photographs show retrogradely labeled neurons (arrowheads) in six regions associated with modulatory input to auditory nuclei. Scale bar = 20 μm.

#### 3.3.3 Inputs from areas associated with defensive behaviors

A broad network of brain regions has been associated with defensive behaviors such as freezing or escape (reviewed by Gu et al., 2025). A number of these regions contained retrogradely labeled neurons after tracer deposit in the NBIC (**Fig. 13**). The deep layers of the superior colliculus contained a very large number of cells, especially on the ipsilateral side, where the cells occupied both intermediate layer and the deep layer (**Fig. 13A**; **Fig. 10, sections 23-30**). Fewer cells were present in these layers contralaterally.

**Figure 13.**
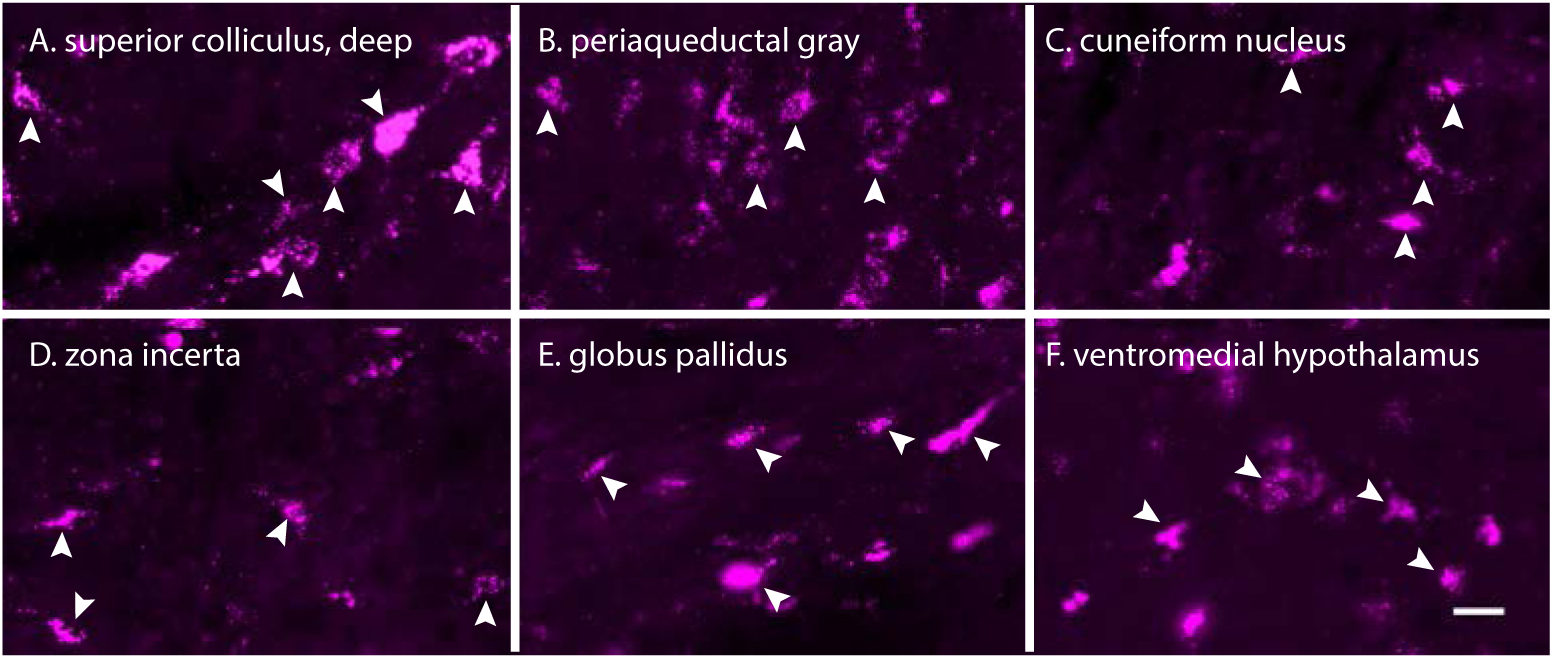
Inputs to NBIC arise from numerous areas associated with defensive behaviors. Photographs show retrogradely labeled neurons (arrowheads) in six of these regions. Scale bar = 20 μm.

The periaqueductal gray (PAG) also contained cells bilaterally with an ipsilateral predominance (**Fig. 13B**; **Fig. 10, sections 23-34**). While these cells were scattered throughout much of the PAG, a dense collection was present in the dorsolateral PAG, ipsilateral to the tracer deposit. Labeled neurons were also present bilaterally in the cuneiform nucleus, an area with poorly defined borders located ventral to the IC (**Fig. 13C**; **Fig. 10, section 20**). Labeled neurons were also numerous in the ipsilateral zona incerta (**Fig. 13D**; **Fig. 10, sections 34, 42**) and globus pallidus (**Fig. 13E**; **Fig. 10, section 42**). Finally, neurons were scattered among several regions of the hypothalamus. These were distributed bilaterally with an ipsilateral predominance. The majority of these neurons were located in the ventromedial nucleus (VMH) (**Fig. 13F**; **Fig. 10, section 42**) and, in fewer numbers, in the lateral hypothalamus (LH) (**Fig. 10, sections 38-47**).

#### 3.3.4 Inputs from areas associated with locomotion, navigation and stress

Retrogradely labeled neurons were located in multiple nuclei related to these functions. In the midbrain, a small but distinct cluster of neurons was located in the Edinger-Westphal nucleus (**Fig. 14A**; **Fig. 10, sections 30, 34**). Clusters of labeled neurons were also present in several thalamic nuclei (**Fig. 14B-D**), including the magnocellular division of the subparafascicular nucleus, the laterodorsal nucleus, and the anterodorsal nucleus (**Fig. 10, sections 38, 42 and 47**).

**Figure 14.**
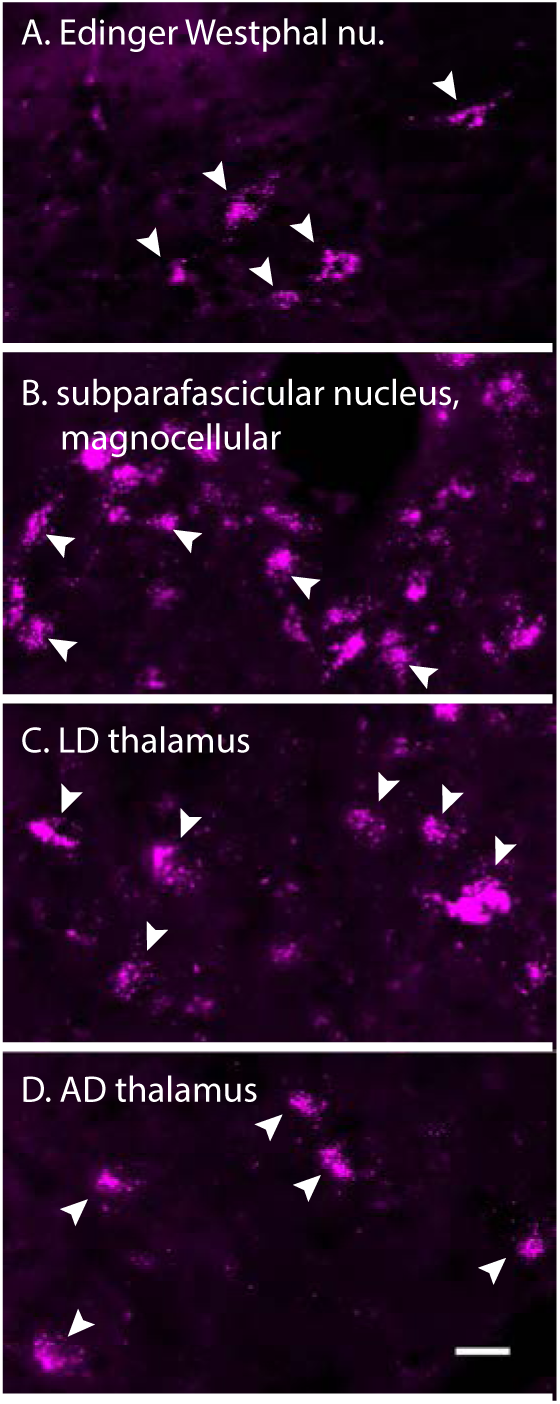
Areas associated with locomotion, navigation and stress project to the NBIC. Scale bar = 20 μm. AD – anterodorsal nucleus; LD – laterodorsal nucleus.

### 3.4 Additional areas that project to NBIC

Finally, retrogradely labeled neurons were routinely observed in several additional cortical and subcortical regions. In the cerebral cortex, this included neurons in the ectorhinal area (**Fig. 8, sections 34-42**). Subcortically, labeled neurons were present in small numbers in the prepositus nucleus (PrMC) (**Fig. 10, section 14**), the intergeniculate leaflet (**Fig. 10, sections 34-38**), and the precommissural nucleus (**Fig. 10, sections 34-38**).

## 4 DISCUSSION

Our results suggest that the NBIC receives input from a wide range of auditory structures, including ascending inputs from midbrain and hindbrain areas as well as descending inputs from the AC and thalamus (**Fig. 15).** These results suggest that the NBIC integrates auditory information from structures throughout much of the central auditory pathway. In addition, we identified inputs from a substantial number of non-auditory areas. A few of these areas – the superior colliculus, dorsal column nuclei and globus pallidus – were identified previously as sources of input to the NBIC, but many regions are identified here for the first time. In the following discussion, we first consider some technical issues then turn to functional implications of these results.

**Figure 15.**
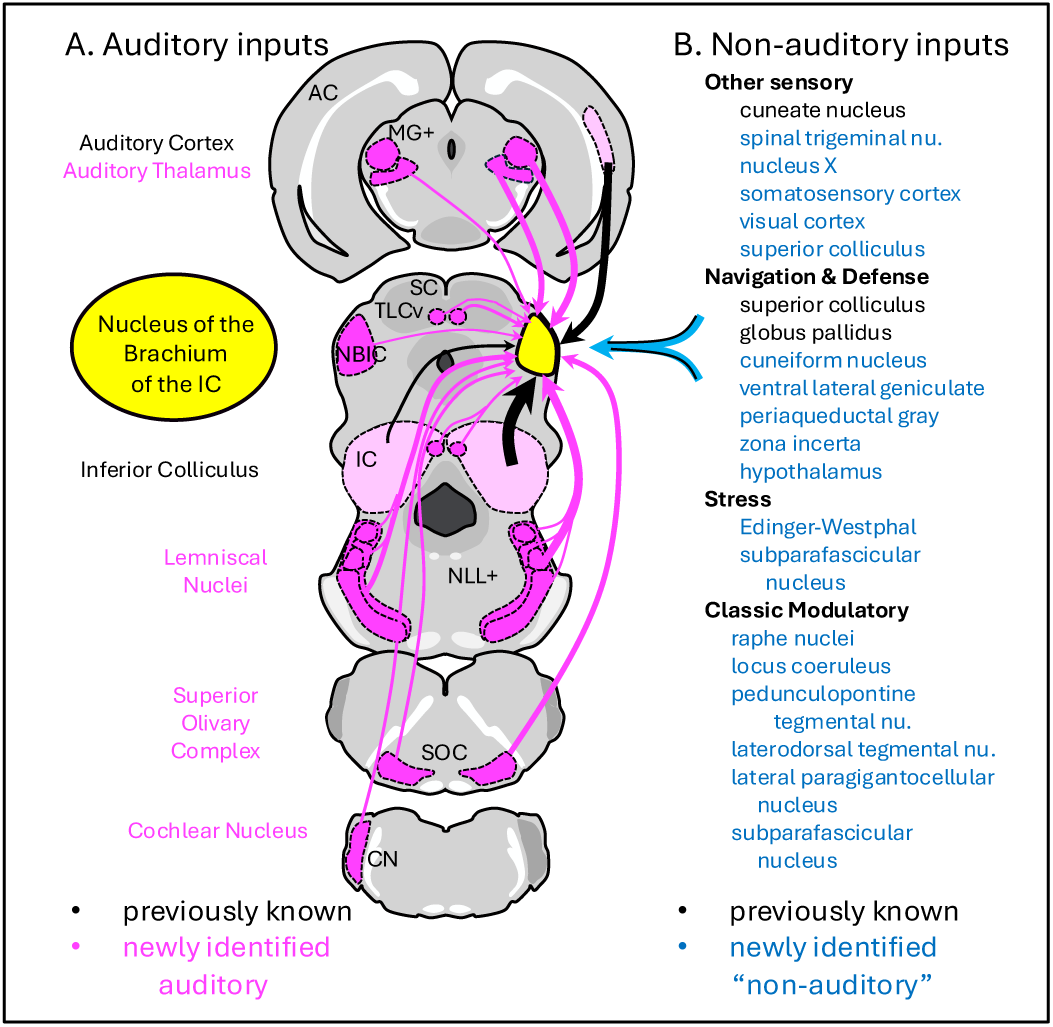
Summary of the sources of input to the NBIC (shown in yellow). **A**. Auditory sources of projections to the NBIC are indicated in outlines of transverse sections through a mouse brain. Light magenta shading and black arrows indicate several major inputs that were known from previous studies and confirmed in the present experiments. Newly discovered inputs are indicated by dark magenta shading and arrows. Arrow thickness represents a qualitative indication of the number of neurons in each region that project to the NBIC. **B**. Non-auditory regions, i.e., regions outside the main auditory pathway, also provide substantial inputs to the NBIC. Individual regions listed in black were identified in previous studies; blue indicates newly identified inputs. AC – auditory cortex; CN – cochlear nucleus; IC – inferior colliculus; LPGi – lateral paragigantocellular nucleus; MG+ - medial geniculate nucleus and adjoining auditory nuclei of the thalamus; NBIC – nucleus of the brachium of the inferior colliculus; NLL+ – nuclei of the lateral lemniscus and adjoining nuclei; nu – nucleus; SC – superior colliculus; SOC – superior olivary complex; TLCv – ventral tectal longitudinal column.

### 4.1 Technical issues

A limitation of retrograde tracers is the possibility of labeling fibers of passage, i.e., labeling cells whose axons traverse the tracer deposit but do not terminate there. We used RetroBeads in our experiments because these tracers are considered relatively immune to labeling fibers of passage (Katz et al., 1984; Schofield, 2008). To address this limitation, we used viral-based anterograde labeling to confirm projections from areas known to send axons through the brachium of the IC, namely the AC, IC and SOC. Anterograde labeling of axons from each of these areas demonstrated terminal axon arbors and boutons in the NBIC.

### 4.2 Functional implications

#### 4.2.1 Newly discovered auditory inputs expand functional possibilities for the NBIC

Our results demonstrate that the NBIC in mice receives major inputs from the AC and IC, as described previously in other species. A major new finding in this study is the discovery of a surprising number of additional auditory inputs to the NBIC. These results not only increase the number of sources of input but greatly expand the extent of the auditory pathway that directly interacts with the NBIC. This includes input from the cochlear nucleus, the point of entry for auditory information into the brain, and a diverse collection of subcortical nuclei associated both with well-known central auditory pathways and with more recently appreciated components, such as the ventral tectal longitudinal column and the semilunar nucleus. How might these additional inputs contribute to NBIC function? Ultimately this must be addressed via physiological and behavioral studies, but the origins of these inputs suggest several possibilities that we discuss below.

Projections from the IC originate most strongly from the IClc and ICd, i.e., the “shell” areas of the IC. These areas are part of the extra-lemniscal IC and have been associated with multisensory integration and coordination of top-down modulatory inputs from the AC (e.g., Souffi et al., 2021; Lesicko and Geffen, 2022; Macias and Llano, 2023). We also document a substantial number of cells in the ICc that project to the ipsilateral NBIC (see **Fig. 2**). While the ICc is the main input to the lemniscal MGv, it also provides substantial input to the MGm, indicating a contribution to the extra-lemniscal pathway (reviewed in Mellott et al., 2014b). Whether the ICc projections to the NBIC represent a broad input from the extra-lemniscal colliculo-thalamic system or a separate lemniscal pathway remains to be determined.

We also discovered projections to the NBIC from several nuclei in the SOC. Ascending projections from the LSO are typically associated with the analysis of binaural cues for spatial hearing, consistent with the proposed role of NBIC projections to the SC (e.g., Yin et al., 2019; Haragopal and Winters, 2023). The SPN is more closely associated with monaural pathways and may be especially important for temporal processing (Dehmel et al., 2002; Kulesza et al., 2003; Kadner et al., 2006).

Projections to the NBIC from the nuclei in and adjacent to the lateral lemniscus also suggest diverse roles. The dorsal, intermediate and ventral nuclei have been associated with “binaural” (DNLL) and “monaural” (INLL and VNLL) systems (reviewed in Schofield, 2005). Adjacent nuclei, such as the sagulum and SLN are less well understood. The sagulum has been associated with the lateral tegmental system, reflecting its projections to the IClc and extra-lemniscal MG (Morest, 1965; Beneyto et al., 1998; Henkel and Shneiderman, 1988). The SLN was recently characterized by its descending projections to the SOC (Gómez-Martínez et al., 2023). The present study reveals a substantial projection from the SLN to the NBIC, indicating that the SLN contributes to both ascending and descending auditory pathways.

The SPFp has long been known to have auditory connections, including inputs from the IC and AC and projections to numerous auditory centers (Yasui et al., 1990, 1992). Interest in this area has grown with the discovery that SPFp provides dopaminergic input to the IC and SOC where it modulates neuronal responses to sound (Nevue et al., 2016a, b; Batton et al., 2019; Hoyt et al., 2019; Valdés-Baizabal et al., 2020). The present study demonstrates SPFp projections to the NBIC. Whether this includes projections from the dopaminergic cells remains to be determined; such projections could support SPFp-driven dopaminergic modulation throughout much of the length of the subcortical auditory pathway.

Finally, the CN contained fewer retrogradely labeled neurons than other sources of projection to the NBIC. However, given their location at the entry point of acoustic information to the brain, CN neurons could provide the fastest input to the NBIC following an auditory stimulus. Projections from the CN to the MG have been associated with short-latency responses of MGm neurons and, like the projections to NBIC described here, arise from both the dorsal and ventral divisions of the CN (Malmierca et al., 2002; Anderson et al., 2006; Anderson and Linden, 2011; Schofield et al., 2014). CN projections to the NBIC may provide similarly fast input to NBIC neurons. It will be interesting to determine whether some NBIC neurons have short-latency responses to acoustic stimuli and, if so, whether those neurons project to the thalamus, to the SC or to both.

#### 4.2.2. Inputs from non-auditory regions further expand the functionality

The present study demonstrates substantial auditory inputs to the NBIC, consistent with physiological studies demonstrating NBIC responses to acoustic stimuli (Slee and Young, 2013, 2014; Schnupp and King, 1997). Visual responses have also been recorded from the NBIC in ferrets, where the superficial layer of the SC was identified as a likely source of the visual sensory input (Doubell et al., 2000). The same study demonstrated that a subset of acoustically-responsive NBIC neurons also responded to visual stimuli, demonstrating multimodal processing by individual neurons. The current study documents similar inputs to the NBIC from the superficial SC and additional inputs from several visual thalamic nuclei (cf. Fig. 7). Somatosensory inputs to the NBIC have also been described via direct projections from the dorsal column nuclei in cats (Wiberg and Blomqvist, 1984). We have demonstrated similar projections in mice along with additional somatosensory inputs from the spinal trigeminal nucleus and nucleus X. Future studies will be needed to assess the extent and nature of convergence of these different sensory inputs to NBIC neurons.

Other sources of input to the NBIC may provide additional sensory information as well as input from non-sensory systems. The zona incerta (ZI) has a lateral sector associated with the auditory system via inputs from the cochlear nucleus, inferior colliculus, auditory thalamus and auditory cortex (Mitrofanis, 2002). Other parts of the ZI are connected with other sensory systems as well as motor and motivational centers (Mitrofanis, 2002; Wang et al., 2019). Our experiments labeled neurons across much of the ZI. Wang and colleagues (2020) suggested that the ZI is involved in global modulation of behaviors based on integration of inputs from multiple systems. A common theme has been the initiation or modulation of defensive behaviors. Such a role has been tied not only to the ZI but to several other areas that we identified as providing input to the NBIC, including the periaqueductal gray and hypothalamus (Gu et al., 2025). A major target of NBIC projections is the SC, stimulation of which can elicit escape behavior (Evans et al., 2018). While the NBIC is not the sole source of auditory input to the SC, our results suggest that the NBIC could provide significant auditory input, possibly including the fastest input, to these defense-related circuits.

Stress modulates many behaviors and has been directly associated with several of the areas we identified as inputs to the NBIC. The Edinger-Westphal (EW) nucleus contains a subgroup of neurons, referred to as the “centrally projecting” component of EW (EWcp) that are distinct from the cholinergic neurons that constitute the parasympathetic component of the EW (Kozicz et al., 2011). The EWcp includes neurons that contain Urocortin 1 and increase their expression of this neuropeptide in response to stress (Konkoly et al., 2022). These neurons are implicated in adaptation to stress, stress modulation of food consumption and sympathetic system responses to stress (Cano et al., 2021; Bluett et al., 2025). The paralemniscal (PL) region contains several neuronal populations that could modulate NBIC function.

Neurons that contain tuberoinfundibular peptide 39 (TIP39, also known as parathyroid hormone 2), are also associated with stress. Neurons containing TIP39 are localized to only a few brain regions, including the PL region as well as the PIN and SPFp, all of which were identified here as sources of input to the NBIC (reviewed by Dobolyi et al., 2010). Neurons containing TIP39 are activated by acoustic stress and are implicated in many aspects of stress-induced behaviors (Palkovits et al., 2009; see reviews by Keller et al., 2022; Dettori et al., 2023). Neuropeptide S is a neuromodulatory peptide present in another population of paralemniscal neurons (Clark et al., 2011; Adori et al., 2015; Huang et al., 2022).

Neuropeptide S has been associated with arousal and anxiolytic effects (Duangdao et al., 2009; Reinscheid and Ruzza, 2021). The possibility that paralemniscal neurons provide neuropeptidergic inputs to the NBIC could support a wide range of modulatory effects, consistent with the varied behaviors associated with the NBIC and its extra-lemniscal connections.

Finally, our results suggest that the NBIC receives input from many of the “classic” neuromodulatory systems, including those that use dopamine, serotonin, acetylcholine or noradrenaline. The major sources of these modulatory inputs to subcortical auditory nuclei originate in the SPFp for dopamine, the locus coeruleus for noradrenaline, the raphe nuclei for serotonin, and the pedunculopontine tegmental nucleus, laterodorsal tegmental nucleus and LPGi for acetylcholine (reviewed by Schofield and Hurley, 2018). Each of these areas contains a variety of neurotransmitter phenotypes, so additional experiments will be needed to confirm that these projections include specific neuromodulators. Such results would suggest that the NBIC, like apparently all auditory nuclei, is subject to modulation via these classic neuromodulatory systems.

#### 4.2.3 Future work: identifying NBIC circuits by relating the inputs to the output pathways

The preceding discussion considers potential roles of the NBIC based on functions associated with its inputs. To understand how this information is used by the NBIC, it will be critical to determine which inputs converge on specific output pathways of the NBIC. Previous studies have focused on two major output pathways from the NBIC. As described in the Introduction, the projection from the NBIC to the SC has been implicated in spatial hearing important for localizing and attending to acoustic stimuli (Thiele et al.,1996; Schnupp and King, 1997; Jiang et al., 1997; King et al., 1998; Nodal et al., 2005; Bednárová et al., 2018; Hu and Dan, 2022). This information can be important for a predator localizing prey and, for the prey, the initiation of defensive behaviors. Previous discussions of these roles have focused on the input to the NBIC from the IC. The present results expand the types of auditory information that may be sent directly to the NBIC. As discussed above, we also identified inputs from non-auditory areas implicated in defensive behaviors. Given the demonstrated role of the SC in defensive behaviors, it is tempting to assume that such inputs target the NBIC neurons that project to the SC. This must be confirmed experimentally.

The second major output pathway from the NBIC is the projection to the auditory thalamus. This pathway terminates in the extra-lemniscal regions with the densest terminations in the dorsal and medial divisions of the MG (Kudo et al.,1984). These thalamic regions are associated with the “diffuse” and “multisensory” components of the parallel colliculo-thalamo-cortical system (Calford and Aitkin, 1983; Rouiller, 1997). Kudo et al. (1984) noted that these thalamic regions are preferentially targeted by projections from the “lateral tegmental system” of Morest (1965), including projections from the IClc, sagulum and DNLL. As shown in the present study, these nuclei also project directly to the NBIC, supporting the concept of a lateral tegmental system. The associated thalamic regions project to a wide range of forebrain structures, including all areas of auditory cortex as well as the amygdala and basal ganglia and are thus implicated in many behaviors. Currently, the auditory cortex is the only input to the NBIC that has been identified as targeting the NBIC-thalamic pathway (Mellott et al., 2014a). It appears likely that these thalamic-projecting NBIC neurons receive many additional inputs.

The NBIC also gives rise to descending pathways. Projections from the NBIC to the IC have been described in rats and mice (Senatorov and Hu, 2002; Patel et al., 2017). Finally, some NBIC neurons appear to project to the cochlear nucleus (in rats: Malmierca et al., 2002; in guinea pigs: unpublished observations). While these descending projections have received little study, they suggest that the NBIC could play a role in the overall efferent auditory system, i.e., the widespread collection of descending pathways that extend from the AC to the cochlea and could modulate acoustic processing along much of the auditory pathway. It will be interesting to see if additional projections from the NBIC come to light, especially given the sensitivity afforded by recent technical developments involving viral and transgenic-mediated expression of fluorescent proteins.

In future work to associate functions with specific NBIC circuits, it will be critical to determine whether individual NBIC neurons innervate two or more of the NBIC targets, including the thalamus, the SC and the IC. The presence or absence of axonal branching has important implications for the function of those circuits (reviewed by Schofield, 2026). It will be interesting to determine whether the NBIC is sending the same information or command signals to, for example, the SC and the thalamus. Is the same information delivered to the IC and, if so, for what purpose? Are similar signals sent to lower centers via descending pathways? The presence of collateral projections (i.e., branching axons) could allow for coordinated action of the NBIC across multiple targets, whereas independent origins of the output pathways could support distinct functional roles.

## 5 CONCLUSIONS

The NBIC is a large nucleus long known for its substantial projections to both the thalamus and the SC. Its projections to the SC have been explored in multiple ways, revealing roles in orienting behavior and in the auditory modulation of attention. Projections from the NBIC to the thalamus have been tied to extra-lemniscal pathways associated with higher order auditory processing and integration with fear processing, motor circuits and multiple sensory systems. Our results have greatly expanded the list of inputs to the NBIC, suggesting that this nucleus could integrate information from the entire extent of the central auditory pathways. Additional inputs support the likelihood of NBIC neurons integrating information from multiple sensory systems as well as a wide range of inputs from non-sensory regions. We conclude that the NBIC is likely to play a role in many aspects of auditory perception, to contribute to acoustically-driven actions such as orienting and defensive behaviors and may also modulate behavior and attention in response to internal state as well as extrinsic stimuli.

## Acknowledgments

This work was supported by the National Institutes of Health grant number NIH R01 DC004391 (to BRS); NIH R01 DC018284 (to MTR); NIH R01 DC017708 (JGM) and UH-NEOMED Summer Research Scholarship (to TH). We thank Nichole Beebe and Michael Kelly for contributions to data generation.

## Author contributions (CRediT)

Dayanara Lohr: Conceptualization, Investigation, Writing, - Original Draft, Writing - Review & editing, Visualization; Thomas Hogan: Investigation, Writing - Original Draft, Visualization; Marina Silveira: Investigation, Writing - Review and Editing; William Noftz: Investigation; Molly Enrick: Investigation; Writing - Review & editing; Michael Roberts: Resources, Writing - Review & editing, Supervision, Funding Acquisition; Jeffrey G. Mellott: Conceptualization, Writing - Review & editing; Brett Schofield: Conceptualization, Investigation, Writing - Original draft, Writing - Review & editing, Visualization, Supervision, Funding Acquisition.

## Footnotes

1 **Abbreviations:** 5M, trigeminal motor nucleus; 5N, trigeminal nerve; 7N, facial nucleus; 7n, facial nerve; 8n, eighth nerve; AAV, adeno-associated virus; AC, auditory cortex; Aq, cerebral aqueduct; AVCN, anteroventral cochlear nucleus; AD, anterodorsal nucleus; Amb, nucleus ambiguus; APT, anterior pretectal nucleus; bic, brachium of the IC; ChAT, choline acetyltransferase; CnF, cuneiform nucleus; CPu, caudate putamen; CN, cochlear nucleus; contra, contralateral; cp, cerebral peduncle; Cu, cuneiform nucleus; DCN, dorsal cochlear nucleus; DR, dorsal raphe nucleus; DLG, dorsal lateral geniculate nucleus; DNLL, dorsal nucleus of the lateral lemniscus; DPO, dorsal periolivary nucleus; EW, Edinger Westphal nucleus; EWcp, centrally projecting subgroup of EW; EYFP, enhanced yellow fluorescent protein; f, fornix; fr, fasciculus retroflexus; GB, green RetroBeads; GFP, green fluorescent protein; GP, globus pallidus; Gr, gracile nucleus; GrCA, granule cell area; I-IV, cortical layers I-IV; IC, inferior colliculus; ICc, central nucleus of IC; ICd, dorsal cortex of IC; IClc, lateral cortex of IC; ICt, intercollicular tegmentum; icp, inferior cerebellar peduncle; IGL, intergeniculate leaflet; INLL, intermediate nucleus of the lateral lemniscus; IO, inferior olive; ipsi, ipsilateral; IV, fourth ventricle; LC, locus coeruleus; LD, laterodorsal nucleus; LDT, laterodorsal tegmental nucleus; lfp, longitudinal fasciculus of the pons; LH, lateral hypothalamus; LHb, lateral habenula; LL, lateral lemniscus; LNTB, lateral nucleus of the trapezoid body; LP, lateral posterior nucleus; LPGi, lateral paragigantocellular nucleus; LSO, lateral superior olivary nucleus; mcp, middle cerebellar peduncle; Me5, mesencephalic trigeminal nucleus; MG, medial geniculate nucleus; MGd, dorsal division of MG; MGm, medial division of MG; MGv, ventral division of MG; ml, medial lemniscus; mlf, medial longitudinal fasciculus; MNTB, medial nucleus of the trapezoid body; MnR, median raphe nucleus; mRt, midbrain reticular nucleus; mt, mammillothalamic tract; NBIC, nucleus of the brachium of the IC; opt, optic tract; PAG, periaqueductal gray; PBG, parabigeminal nucleus; pc, posterior commissure; PCOM, nucleus of the posterior commissure; PIN, posterior intralaminar nucleus; PL, paralemniscal area; Pn, pontine nuclei; PP, peripeduncular nucleus; PPT, pedunculopontine tegmental nucleus; Pr5, principal sensory trigeminal nucleus; PrMC, prepositus nucleus, magnocellular part; PVCN, posteroventral cochlear nucleus; pyr, medullary pyramid; pyx, pyramidal decussation; RB, red RetroBeads; RF, rhinal fissure; RN, red nucleus; ROb, raphe obscurus nucleus; Rt, reticular nucleus of the thalamus; Sag, sagulum; SC, superior colliculus; SCd, deep layers of SC; SCs, superficial layers of SC; scp, superior cerebellar peduncle; SLN, semilunar nucleus; sm, stria medullaris; SN, substantia nigra; sp5, spinal trigeminal tract; SP5, spinal trigeminal nucleus; SPFm, magnocellular subparafascicular nucleus; SPFp, parvocellular subparafascicular nucleus; SOC, superior olivary complex; SPN, superior paraolivary nucleus; str, superior thalamic radiation; TIP39, tuberoinfundibular peptide; TLCv, ventral tectal longitudinal column; V, VI, cortical layers V and VI; VGAT, vesicular GABA transporter; VLG, ventral lateral geniculate nucleus; VMH, ventromedial hypothalamic nucleus; VNLL, ventral nucleus of the lateral lemniscus; VNTB, ventral nucleus of the trapezoid body; VPM, ventral posteromedial nucleus; VPL, ventral posterolateral nucleus; x, nucleus x; xscp, decussation of the scp; ZI, zona incerta.

